# Tissue rupture and atypical tubulogenesis coordinate *de novo* organ regeneration

**DOI:** 10.64898/2026.12.08.772261

**Authors:** Allison P. Kann, Vikram Chandra, Mansi Srivastava

## Abstract

Whole-body regeneration rebuilds entire organs from scratch, but the underlying cellular assembly processes are poorly understood. Here, we show that *de novo* pharynx regeneration in the acoel *Hofstenia miamia* follows a stereotyped sequence: stem cell-derived progenitors aggregate, separate into clusters, and converge into a tube. This sequence requires extrinsic, extra-pharyngeal drivers: muscle contractions squeeze the syncytial gut, rupturing the epidermis to simultaneously form an oral opening and split pharyngeal cells into bilateral clusters. Rupture-induced MEK/ERK signaling is needed for pharyngeal clusters to converge, and these cells wrap around the gut to form a new tube before clearing the tissue to reveal a lumen. Together, these findings identify a new morphogenetic mechanism of organogenesis, where coordinated rupture and atypical tubulogenesis combine to solve topological challenges during *de novo* organ regeneration.

## Main Text

*De novo* organ formation (*i.e.* the construction of complex structures without pre-existing templates) is one of the most remarkable feats of regenerative biology. While many animals can repair damaged tissue by extending or repairing existing structures, animals capable of whole-body regeneration (WBR) are able to rebuild entire organs after any arbitrary injury (*1–3*). This regenerative capacity comes from each animal’s population(s) of resident stem cells, which vary in potency and distribution across species (*4–8*). Some animals, like planarians and acoels, rely on a broadly distributed population of adult pluripotent stem cells (aPSCs, also called neoblasts) to repair and rebuild their bodies after injury (*5*, *9*, *10*). WBR has largely been investigated at the molecular and genetic levels, identifying transcriptional programs of fate specification and differentiation and positional information systems that guide stem cell progeny to their correct locations (*2*, *3*, *11–14*). Although these studies broadly explain how cells are guided to the correct location and how aPSCs decide which fates to adopt, building a new organ requires much more. Once cell type-specific progenitors reach their terminal locations within a fragment, they must then self-organize into three-dimensional, functional organs. While many genes involved in this type of organization have been identified (*11*, *13*, *15*, *16*), the physical and morphogenetic mechanisms that drive *de novo* organ assembly remain largely uncharacterized.

The acoel worm *Hofstenia miamia* is a new research organism for studying WBR, belonging to the early-diverging phylum Xenacoelomorpha (Fig 1A-B) (*8*). *Hofstenia* is amenable to transgenesis, RNA interference, and genome editing, is enabled by substantial genomic and transcriptomic resources, and its small body size allows imaging of internal structures throughout regeneration (*9–11*). *Hofstenia’s* aPSC population is scattered in the parenchyma of the animal (Fig 1C); upon injury, aPSCs proliferate and differentiate to replace missing cell types (*2*, *4*, *5*, *10*, *11,15*). Among the organs that regenerate *de novo* in *Hofstenia* is the pharynx, an internal tube that begins at the anterior mouth and extends approximately halfway down the anterior-posterior axis of the worm (Fig 1D) (*12*). Because the pharynx can be completely removed via transverse amputation, it has previously been used as a readout of successful anterior regeneration (*20*). How tail fragments overcome the topological challenge of building a brand-new hollow tube within solid tissue, however, has remained unstudied. Here, we outline the morphogenetic sequence of pharynx regeneration in *Hofstenia*, resolving it into distinct temporal stages. We find that muscle contraction-driven gut movements cause epidermal rupture, separating pharyngeal cells into two discrete clusters. These displaced pharyngeal progenitors subsequently reconnect around the gut in a MEK/ERK signaling-dependent manner before clearing the lumen, revealing a new mode of tube formation in which a neighboring tissue transiently fills the luminal space.

**Figure 1.**
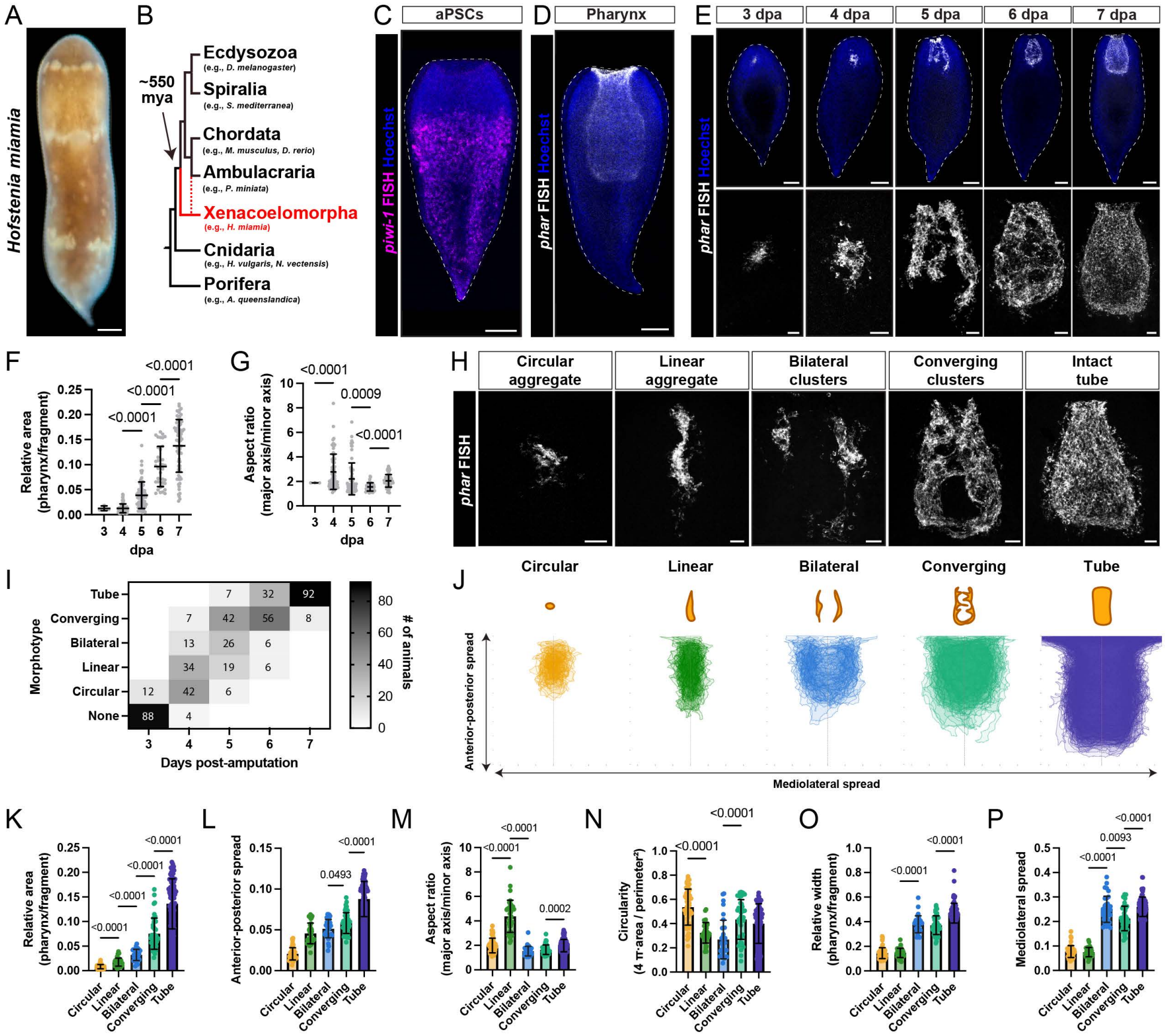
*Hofstenia miamia* undergo a stereotyped morphogenetic trajectory to build a *de novo* pharynx during anterior regeneration. (**A**) A juvenile *Hofstenia miamia.* **(B)** A simplified phylogenetic tree showing the position of acoels (red, Xenacoelomorpha) relative to other major clades. Dashed line represents proposed alternative placement of acoels within deuterostomes. **(C-D)** Fluorescent *in situ* hybridization (FISH) images showing the localization of adult pluripotent stem cells (aPSCs) (C) and the pharynx (D) in juvenile worms. **(E)** FISH time course showing pharynx regeneration (*phar*) following transverse amputation. dpa = days post-amputation. **(F-G)** Quantifications of pharynx relative area (F) and aspect ratio (G) across 3-7 dpa. **(H)** The five morphotypes of regenerating pharynges. **(I)** Sequential emergence of morphotypes over time. **(J)** Pharynges can be segmented, outlined, and overlaid to show similarity in spatial distribution (anterior-posterior spread on the y-axis and mediolateral spread on the x-axis) within morphotypes. See Methods for more details. **(K-P)** Quantifications of relative pharynx area (K), anterior-posterior spread (L), aspect ratio (M), circularity (N), relative pharynx width (O), and mediolateral spread (P) when binned by morphotype. All images are representative of at least 4 independent experiments; data represent n=75 (F-G, K-P) or n=100 (I) animals per time point. Analyses by one-way ANOVA with multiple comparisons; error bars represent Mean ± SD in all graphs. Raw values are provided within Source Data file 1. Scale bars: 100µm (C, D, E (top row)), 25µm (E (bottom row), H).

### *De novo* pharynx regeneration follows a consistent morphogenetic trajectory despite temporal variability

We began by assessing regeneration dynamics of the primary cell types that comprise the pharynx: pharyngeal epithelium and muscle. The gene *phar* has been previously characterized as a marker of pharyngeal epithelial cells (PECs) (*14*, *15*); we performed fluorescent *in situ* hybridization (FISH) for *phar* to assess PEC distribution in regenerating tail fragments from 0-8 days post-amputation (dpa). No PECs were detectable until 3-4 dpa, when they emerged as an aggregate in the anterior region of the fragment (Fig 1E). By 7 dpa, most pharynges (92%) had formed a tube (Fig 1E). In contrast, while anterior musculature changed during PEC organization, rings of pharyngeal muscle were only visible at late stages (8 dpa) and beyond - appearing in an anterior-to-posterior progression after the formation of a complete epithelial tube (Fig. S1A-B). Given that the pharyngeal epithelium assembles before muscle, we focused our attention on these PECs, asking how they organize to form a hollow tube.

Quantifications of the PEC population showed a constant increase in total area relative to each fragment over time, suggesting that new cells were being added throughout regeneration (Fig 1F). We reasoned that this addition could be through either local proliferation of PECs or recruitment of stem cell progeny. In planarians and acoels, organ assembly is downstream of directed migration of progenitors in response to positional control genes (*5*, *23*). Previous work in *Hofstenia* has shown that proliferation is limited to the stem cell population during homeostasis (*5*). We found this to be true throughout anterior regeneration: the majority (94-97%) of pH3+ mitotic cells co-expressed the aPSC marker *piwi-1* from 3-7 dpa (Supp Fig 1C-E). These data are consistent with the model of directed migration of aPSCs and indicate that expansion of the PEC population occurs via accumulation of aPSC progeny rather than by local proliferation.

Although the PEC population grew progressively in relative area, width, anterior-posterior spread, and mediolateral spread over time, we observed variability in shape measurements (e.g. aspect ratio, circularity) across time points (Fig. 1F-G, Fig S2A-D). We reasoned that this variability might emerge from slight differences within each fragment (i.e. size, number of aPSCs, pre-existing variation in homeostatic turnover) that shifted the temporal dynamics of regeneration across individuals. To account for this heterogeneity, we sampled and visualized a large number of regenerating animals (n=100 per time point) and found that each pharynx could be grouped into one of five distinct morphotypes: circular (present in a central cluster in the interior of the fragment), linear (organized in a central line, extending along the AP axis), bilateral (at least two clusters with space between them), converging (organized in a 3-dimensional structure but containing visible discontinuities), and tube (an uninterrupted tube) (Fig 1H, Fig. S2E).

By mapping morphotype category on the regenerative time point of each image, we found that these categories emerged in a sequential temporal trajectory (Fig 1I). Binned by morphotype rather than by time point, pharynges showed consistent spatial expansion, relative area, and anterior-posterior spread across groupings (Fig 1J-L). The heterogeneity of shape measurements also largely resolved when sorted by morphotype (Fig. 1M-N). Quantifications of relative width and mediolateral spread followed spatial trends – circular and linear aggregates displayed similar measurements, followed by significant increases in both metrics at downstream stages (Fig 1O-P).

To complement and corroborate our use of the *phar* marker, we also visualized PECs using other methods. The cytoskeletal dye SiR-Actin (*15*) and the *EpiA:RFP* transgenic line (*5*) both label PECs, and showed the same trajectory as the *phar* FISH time courses (Fig S2F-G). Further, these markers enabled improved visualization of cell morphology, including cellular extensions that suggested a migration of PECs towards each other during the convergence stages (Fig. S2H). Together, these observations establish the morphogenetic trajectory that PECs follow to reassemble *de novo* – aggregating in the anterior end of each fragment from a dispersed population of stem cells, separating, and converging to complete the formation of an epithelial tube. We next sought to explain this trajectory at the tissue level, beginning with the transition from central aggregates to bilateral clusters.

### The anterior epidermis fractures during pharynx formation, creating an opening for the mouth

During pharynx regeneration, PECs must organize radially to form a tube – ultimately creating a hollow organ inside a dense, cell-packed region. Quantifications of mediolateral spread and relative width of pharynges showed a significant jump rather than progressive increase between linear and bilateral clusters, suggesting an abrupt separation (i.e. physical displacement) as opposed to a more gradual collective cellular migration (Fig 1O-P). This prompted us to investigate whether mechanical changes, particularly those mediated by other tissues, may be involved in the spatial positioning of PECs. Looking broadly at cellular distribution within anterior tissue (using Hoechst to label nuclei), we noticed distinct changes in cell density across morphotypes. Circular and linear morphotypes showed internal aggregates of cells (the growing PEC clusters), with even distribution of cells at the periphery (Fig 2A). In contrast, bilateral stages showed a clear central disruption, with few nuclei visible in between PEC clusters or at the anterior end (Fig 2A, arrowheads). This disruption was transient; converging morphotypes appeared to bring the anterior edge back together before resolving into a tube (Fig 2A). We hypothesized that the physical disruption was opening the tissue to form a mouth and create space for the new pharyngeal tube.

**Figure 2.**
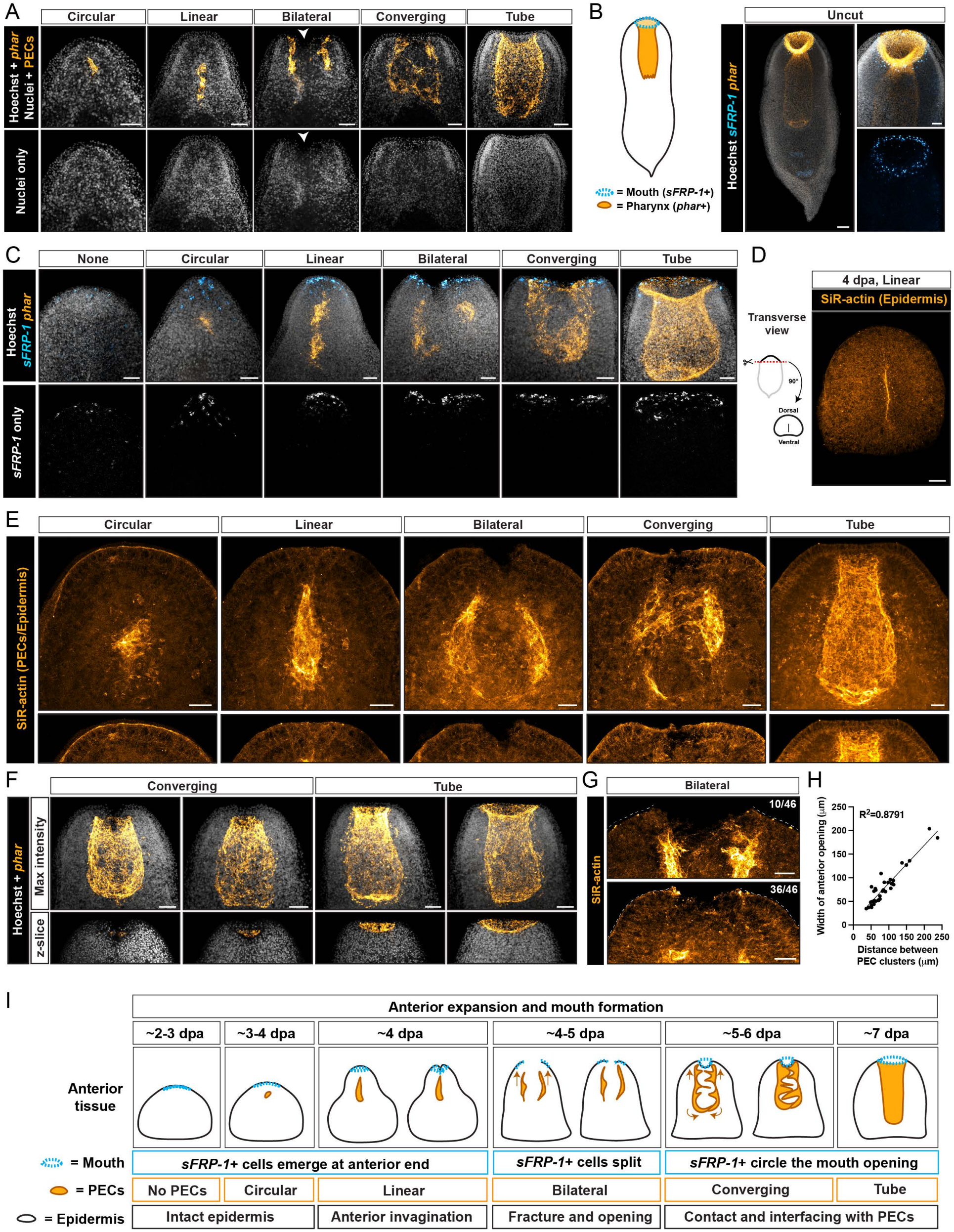
The anterior epidermis invaginates and fractures during PEC assembly, forming the future mouth. **(A)** Representative images showing changes in anterior tissue composition during PEC assembly. Arrowhead indicates fracture. **(B)** Schematic and representative images of the mouth (*sFRP-1+,* blue) relative to the pharynx (*phar+,* orange) in uncut animals. **(C)** Representative images showing PECs and the putative mouth in regenerating tail fragments. **(D)** Transverse view of the anterior epidermal invagination at 4 dpa during linear PEC organization. **(E)** PEC morphotypes correlate with changes to the epidermis, notably a disruption at the bilateral stage. Bottom row shows the same images, cropped and brightened to highlight the anterior epidermis. **(F)** PECs expand anteriorly during late stages of regeneration, ultimately spreading to form the mouth. Top images are maximum intensity projections; bottom images are single z-slices of the same animals showing the expansion of PECs. **(G-H)** Representative images (G) and quantification (H) of the correlation between width of the anterior opening and distance between bilateral PEC clusters. Numbers in G represent animals that show proximity (top) vs. distance (bottom) between epidermis and PECs. **(I)** Schematic showing anterior expansion of PECs and mouth formation during regeneration. Arrows indicate directionality of PEC movements. All images are representative of at least three independent experiments; data represent n=34 animals (H). Raw values are provided within Source Data file 1. Scale bars: 50 µm (A, C-E), 100 µm (B), 25µm (E, G).

We used the anterior marker *sFRP-1* (*3*), which is expressed around the opening of the pharynx, to examine mouth formation (Fig 1B). We found that *sFRP-1+* cells appeared prior to the emergence of PECs during pharynx regeneration, localized at the anterior end throughout pharyngeal assembly and ultimately ringing the mouth of the new pharynx (Fig 2C). We next asked whether this anterior region experienced similar morphogenetic changes as those involved in mouth formation across other species. Well-studied developmental mechanisms, such as for the formation of a stomodeum, involve the invagination of the ectodermal/epidermal layer to meet inner endodermal/pharyngeal cells (*17*). Only after this contact occurs does the epidermal layer break down to form an oral opening, ensuring that internal cells are contained underneath an intact epithelial layer at all times (*18*). We therefore asked whether the epidermis invaginated at this anterior site and contacted PECs prior to disruption.

We found that the *Hofstenia* epidermis invaginated at early stages of pharynx formation, evident as a dense ingression of actin signal that extended ventrally along the midline and ended internally just anterior to the growing PEC cluster (Fig 2D, Fig S3A). The bilateral stage also showed a clear break in the epidermis, opening at the anterior end before re-epithelializing during convergence and tube formation (Fig 2E). Interestingly, however, PECs appeared to meet the epidermis only at later stages, expanding anteriorly to form the mouth during convergence and tube formation (Fig 2F). The epidermis therefore appeared to be breaking down without reliably establishing contact with PECs, a process distinct from typical mouth formation. We further investigated interactions between the epidermis and PECs and found that most fragments at the bilateral stage (36/46, or 78%) did not show contact between the two tissues (Fig 2G). We also observed variability in the appearance of clusters across animals. Some animals had clusters that were slightly connected to each other at the posterior end, a few showed only one displaced cluster despite a clear anterior fracture, and others had multiple disconnected segments along the anterior-posterior axis of each side (Fig S3B). There was also little correlation between the area (R^2^=0.2046) or length (R^2^=0.1186) of clusters within the same animal, suggesting that whatever event was splitting the clusters was agnostic of PEC dynamics (Fig S3C-D). Despite this heterogeneity in PEC organization, we found that the width of the epidermal opening was closely correlated with the distance between the anterior region of bilateral PEC clusters (R^2^=0.8791) (Fig 2H). Together, these analyses suggested a fracture event that simultaneously opened the epidermis and separated PECs.

Together, these data showed that anterior tissue undergoes physical changes during early pharynx regeneration. The epidermal layer invaginates as PECs increase in area, specifying an anterior site that opens and forms the mouth (Fig 2I). We next asked whether movements of neighboring tissues were involved in this event.

### Muscle contraction squeezes the syncytial gut, which breaches the anterior epidermis and bilaterally displaces PEC clusters

*De novo* pharynx formation is part of a broad anterior program, involving the simultaneous regeneration of neighboring tissues within the same fragment. Although rings of pharyngeal muscle do not emerge until after the epithelial tube has formed (Fig S1A-B), *Hofstenia* possess an elaborate network of non-pharyngeal muscle that both provides positional information and allows the animals to move and change posture (*3*). Muscle contraction has been previously implicated in tissue rupture events in other regenerating animals (e.g. mouth formation in cnidarians (*26*) and body fissioning in planarians (*27*)), and we asked whether muscle could be similarly involved in this anterior split. As PECs aggregated and expanded in size, muscle fibers appeared to cave inwards at the anterior end before becoming disrupted during the bilateral stage (Fig 3A). This suggested a role for muscle in the epidermal invagination and fracture, prompting us to investigate the dynamics of this tissue.

**Figure 3.**
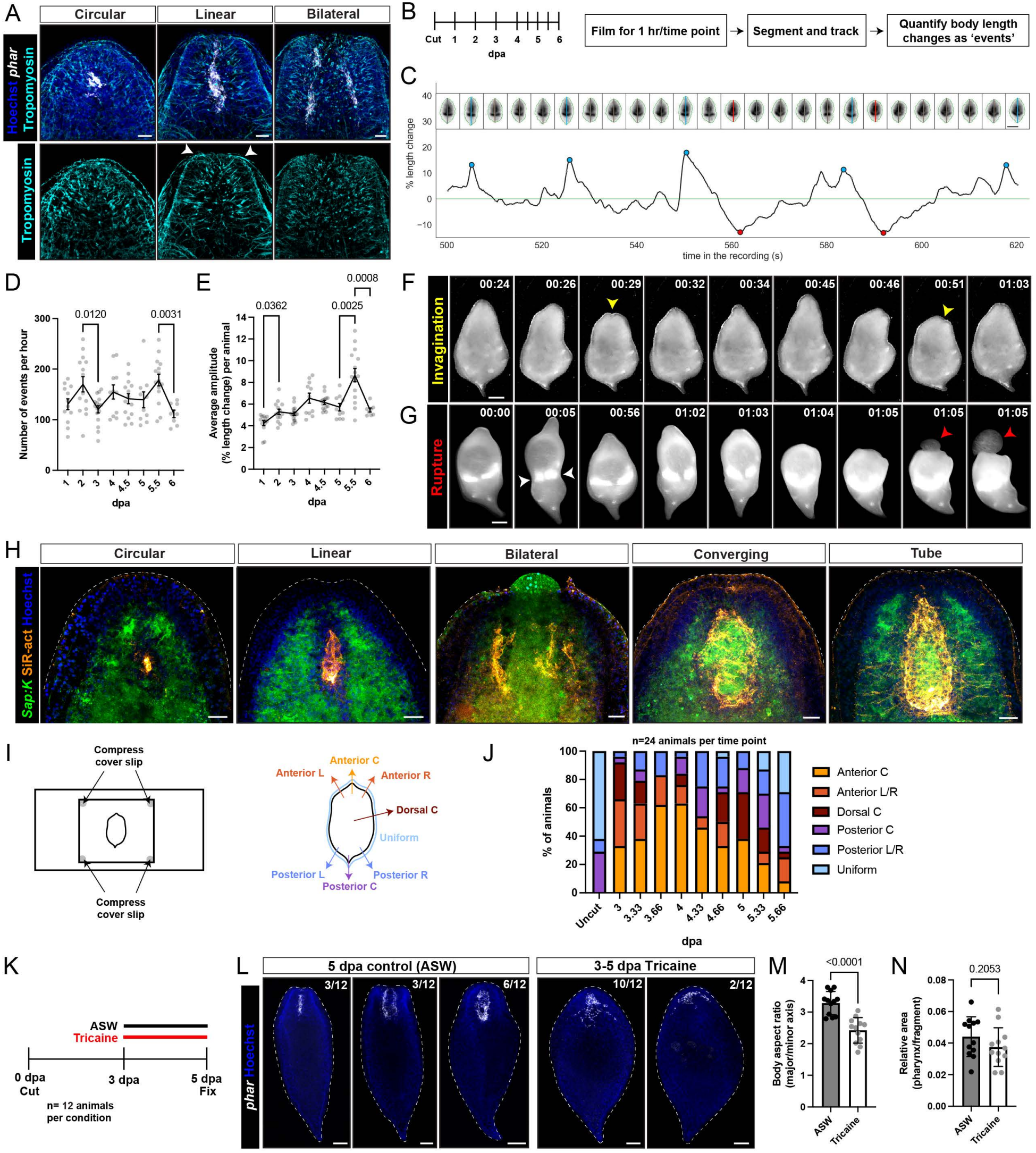
Muscle contractions squeeze the gut and rupture the anterior epidermis. (**A**) Representative images of muscle reorganization within the anterior tissue as PECs split bilaterally. **(B)** Schematic of live imaging experiment. **(C)** Representative images of contraction (red) and elongation (blue) events during anterior regeneration. **(D-E)** Quantifications of the number of events per hour (D) and the average amplitude of each event (E) across time points. Each individual data point represents the mean of one animal’s events. **(F)** Screenshots of Movie S2 showing axial contraction and epidermal invagination (yellow arrowheads). **(G)** Screenshots of Movie S3 showing body cinching (white arrowheads) and contraction preceding anterior rupture(red arrowheads). **(H)** Representative images showing gut distribution across PEC morphotypes. **(I-J)** Schematic (I) and quantification (J) of the compression assay, in which animals are compressed between a cover slip and a slide. See Methods for more details. **(K-N)** Overview of tricaine inhibition experiment (K), representative images of PEC distributions (L), and quantifications of body aspect ratio (M) and relative pharynx size (N) following tricaine treatment. All images are representative of at least three independent experiments; data represent n=24 (J) or 12 (M-N) animals per condition. Analyses by one-way ANOVA with multiple comparisons (D-E) or unpaired *t* test with Welch’s correction (M-N); error bars represent Mean ± SD in all graphs. Raw values are provided within Source Data files 1-2. Scale bars: 25µm (A, H), 100µm (F-G, L).

To study body-wide muscle activity during pharynx regeneration, we imaged tail fragments at regular intervals across one week of regeneration (Fig 3B, Movie S1). We imaged twice at 4 and 5 dpa, as this was the primary window in which the bilateral morphotype was observed (Fig 1I).

By tracking body length over time, we found that fragments repeatedly extended and contracted along their anterior-posterior axes at every time point – providing a quantitative readout of muscle movements (Fig. 3C-D, Fig S4A-B, Movie S1). We tracked these events (quantified as the percent change in body length) and found that both elongations and contractions increased in average amplitude over the course of regeneration, peaking at 5.5 dpa (Fig. 3E, Fig. S4C-D). We next asked whether these large contraction and elongation events were associated with the anterior fracture in regenerating tail fragments.

To observe these movements in more detail, we imaged individual 4 and 5 dpa fragments at higher magnification. In this smaller dataset (n=6), we saw the same anterior-posterior contractions and elongations as measured in our large datasets (Fig 3C-D), as well as the previously described epidermal invagination (Fig 2E) in 4 dpa animals (Fig 3F). This invagination was exacerbated as animals contracted their bodies, suggesting a physical coupling of muscle and epidermal dynamics (Fig 3F (yellow arrowheads), Movie S2). Half of the observed animals contracted and cinched their midsection before expelling debris through the anterior epidermis – presumably creating the oral rupture seen in fixed images (Fig 3G, Movie S3). This release of cellular debris prompted us to investigate the role of the gut in this rupture.

*Hofstenia* possess a syncytial gut (a trait shared with other xenacoelomorphs), formed through the fusion of mononuclear endodermal cells (*8*,*17*). We tracked changes in tissue distribution using the gut-specific transgenic line *Sap:Kaede* and saw a clear reorganization as the pharynx assembled. Gut surrounded PECs during aggregation, but the bilateral stage showed gut occupying the space between PEC clusters and emerging from the open anterior end (Fig 3H). To parse the exact timeline of this tissue reorganization, we leveraged the *Sap:Kaede* line and live-imaged fragments undergoing anterior rupture at a higher resolution (Fig S4E). In the seconds following rupture, gut tissue is clearly seen at the open wound and subsequently pushed to the midline – identical in localization to the fixed images of bilateral morphotypes (Fig S4F, Movie S4). These data outline a physical mechanism by which muscle contractions squeeze the gut, pushing it anteriorly to rupture the anterior epidermis and split PECs into bilateral clusters.

For such a tissue rupture to consistently occur at the anterior pole, we reasoned that some feature(s) of this location, such as cellular geometry, changes in extracellular matrix, and/or other structural weakness, may make it prone to opening. To determine whether a weak anterior point emerged over time, we performed compression assays on uncut animals and regenerating tail fragments. We placed animals on a glass slide, sandwiching them with a cover slip before applying uniform pressure on all sides (Fig 3I). While uncut animals displayed uniform epidermal disruption (holes emerging at multiple points along the body) or posterior rupture, we observed a clear peak around 4 dpa in the frequency of tail fragments that ruptured directly through the center of the anterior epidermis (63%) (Fig 3J). This suggested a temporal change in epidermal strength that preceded rupture, correlating with an increase in contractile movements and ultimate emergence of the bilateral PEC phenotype (Fig 1I).

Finally, we asked whether muscle contraction was functionally required for anterior rupture and PEC separation. We incubated regenerating animals in the anesthetic tricaine to inhibit neuromuscular activity during the rupture window (3-5 dpa) (Fig 3K) (*15*, *20*). Control animals showed the expected range of morphologies, but all animals treated with tricaine showed aberrant phenotypes: PECs were abnormally scattered at the anterior end (a phenotype not seen in untreated conditions), no bilateral PEC clusters were observed, and all fragments failed to form a mouth (Fig 3L). These tricaine-treated animals also presented with shorter, rounder bodies (quantified as a decrease in body aspect ratio) compared to controls, presumably due to the prevention of muscle elongation events (Fig 3M). The PEC populations in tricaine-treated fragments appeared smaller in total area than controls, but when normalized to the size of the fragment there was no difference between the two conditions (Fig 3N). This implicates muscle contraction as a necessary driver of several regenerative steps, most notably the formation of an anterior rupture.

Muscle contraction therefore drives mechanical changes in regenerating tail fragments that lead to anterior organization. Specifically, muscle contracts and elongates the fragment along the anterior-posterior axis, squeezing the syncytial gut and culminating in a rupture at a weakened point in the anterior epidermis. This rupture separates PECs into bilateral clusters in a process that appears decoupled from PEC recruitment. We next asked how these bilateral clusters resolve to form a three-dimensional tube.

### Rupture-induced MEK/ERK signaling couples epidermal closure with PEC convergence

The displacement of PECs corresponds to a rupture of the epidermis, prompting us to ask whether injury-response signaling is activated post-rupture and whether it impacts the subsequent convergence of PECs. Phosphorylated ERK (pERK), identified as driver of the early injury response in *Hofstenia* and other regenerative animals (*8*, *30–33*), was not detectable in early stages of pharynx regeneration but was enriched in PECs and the open wound site (in both epidermal and more internal cells) following rupture (Fig 4A). This pERK signal persisted through PEC convergence but was not detectable once PECs formed a tube (Fig 4A-B). We observed high variability in pERK levels across fragments, likely due to the temporal heterogeneity of rupture, which suggested that the signal may be a transient injury response rather than a sustained state. To confirm that epidermal rupture is sufficient to induce pERK, we returned to our compression assay – allowing animals to recover for one hour post-compression before assessing pERK localization (Fig 4C). We found that, regardless of where animals ruptured, pERK was present in a pattern similar to that seen in our bilateral morphotypes (Fig 4D). This indicated that ERK phosphorylation is a direct response to injury itself, not a pre-programmed event at the anterior end. We next asked whether this pERK signal was necessary for downstream convergence.

**Figure 4.**
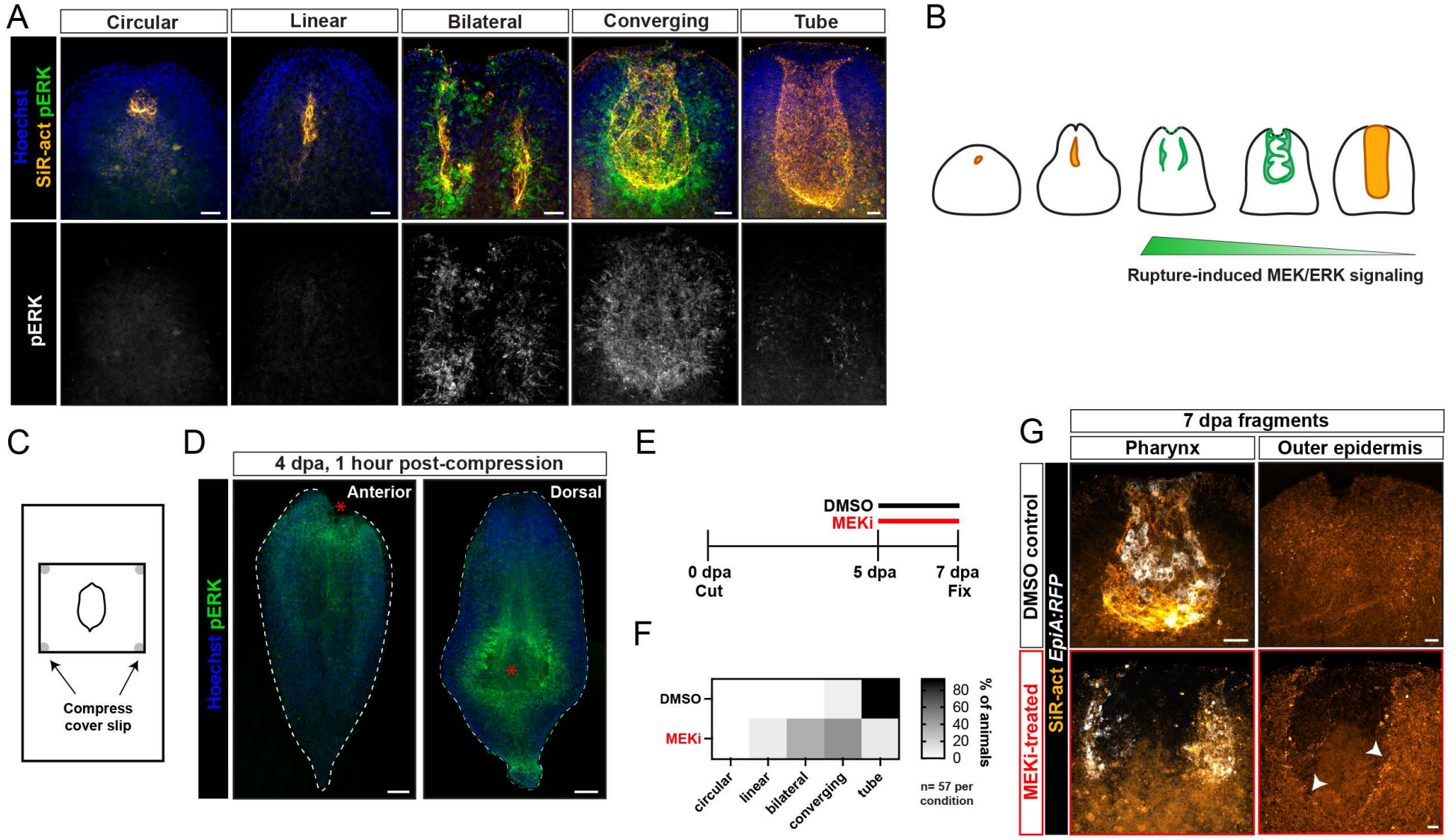
Rupture-induced MEK/ERK signaling is required for pharyngeal convergence. (**A-B**) Representative images (A) and schematic (B) showing pERK expression across PEC morphotypes during anterior regeneration. **(C-D)** Schematic (C) and representative images (D) of cover slip compression assay and wound-induced pERK expression 1-hour post-compression. Red asterisk indicates site of rupture. **(E-G)** Schematic (E), quantification (F), and representative images (G) of MEK inhibitor treatment from 5-7 days post-amputation (dpa). All images are representative of at least three independent experiments; data represent n=57 animals per condition (F). Raw values are provided within Source Data file 1. Scale bars: 25µm (A, G), 100µm (D).

To perturb pERK signaling, we incubated animals with the MEK inhibitor U0126 from 5-7 dpa (during the window of convergence) (Fig 4E). This inhibition produced two phenotypes: PEC clusters failed to converge from their bilateral positions and the epidermal rupture failed to close, with enlarged wounds spreading along the AP axis (Fig 4F-G, Fig S5A). This phenotype was temporally specific; animals treated with MEKi for the same amount of time later in the regeneration process (from 6-8 dpa) were indistinguishable from DMSO controls (Fig S5B-D). Bulk RNA sequencing of anterior tissue from control and 5-7 dpa MEKi-treated fragments showed downregulation of epidermal and epidermal progenitor genes but upregulation of gut genes (Fig S5E-G). These data are consistent with the phenotype seen in MEKi-treated animals: the epidermis fails to repair itself and the PECs cannot meet to form a tube, likely resulting in escape of the gut through the anterior opening.

MEK/ERK signaling at the anterior rupture site therefore transduces mechanical injury into downstream morphogenetic responses, acting as an instructive cue to coordinate epidermal closure and PEC convergence. Both processes must occur simultaneously for tube formation to succeed.

### PECs converge around interstitial gut, revealing an atypical mode of tubulogenesis

The final step in pharynx formation is tube formation. During convergence, bilaterally-displaced PECs extended toward the midline to make contacts with cells from the opposing cluster. Rather than a simultaneous circumferential closure, however, the tubular structures formed progressively, and we observed distinct early and late stages of convergence (Fig 5A-C). Early stages showed streams of PECs connecting the two bilateral clusters, but with large gaps present and a lack of 3-dimensional continuity (Fig 5A-B, Movie S5). In contrast, late stages of convergence were characterized by PEC clusters that had almost merged to form a tube but contained clear holes in the structure (Fig 5C, Movie S6). Live imaging of *EpiA:RFP* animals revealed that these gaps were stable in the short-term; despite body-wide muscle contractions, PECs were not displaced nor did we observe dynamism of cell protrusions (Fig 5D, Movies S7-S8). This suggested that the gaps between cells were likely being filled by new PECs joining the pharynx rather than movement or expansion of existing cells. The presence of holes in the growing pharynx is incompatible with well-established processes of *de novo* lumenogenesis (e.g. cord hollowing, cavitation, inflation (*26*, *27*)) and we therefore asked how the lumen was formed and what was inside the growing tubes.

**Figure 5.**
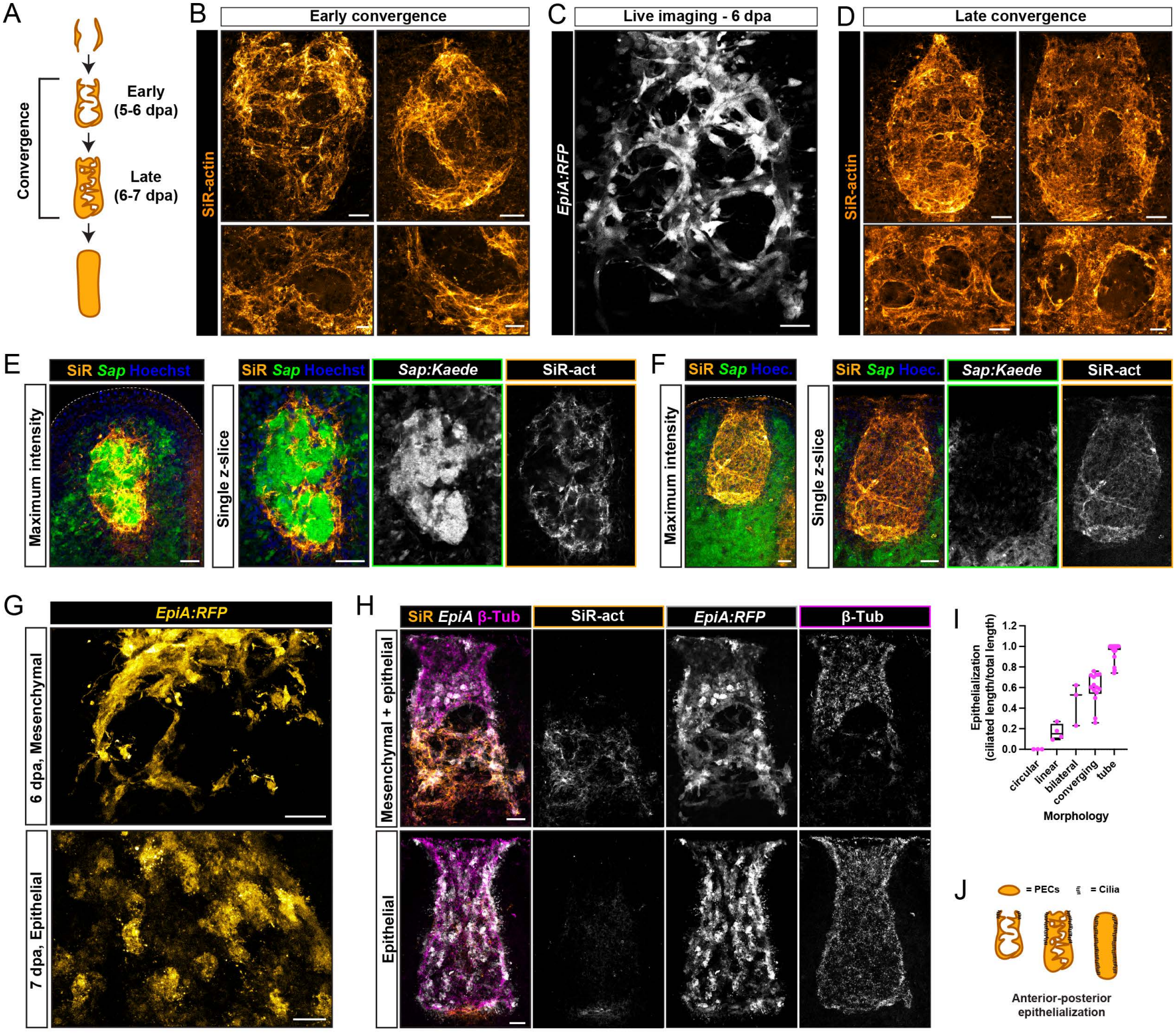
Pharyngeal cells converge around interstitial gut to form a tube, epithelializing in an anterior-posterior gradient. **(A)** Schematic showing gradual PEC convergence. **(B-C)** Representative images showing PECs at early (B) and late (C) stages of convergence, stained with SiR-actin. **(D)** Converging PECs in an *EpiA:RFP* transgenic animal, showing similar distributions to (C). **(E-F)** PECs surround the syncytial gut (labeled with a *Sap:Kaede* transgene) during convergence (E) before clearing the new tube (F). (G) *EpiA:RFP* animals show distinct differences in mesenchymal (top) vs. epithelial (bottom) cell morphologies during pharynx regeneration. **(H-J)** Representative images (H), quantification (I), and a schematic (J) of the anterior-to-posterior spread of epithelialization during pharynx assembly. All images are representative of at least three independent experiments; data represent n=50 animals (I). Raw values are provided within Source Data file 1. Scale bars: 25µm (B-C (top), D-H), 10µm (B-C (bottom)).

Given that PEC clusters are separated by the syncytial gut at the bilateral stage (Fig 3H), we reasoned that PECs must be navigating around this tissue during convergence. Indeed, *Sap:Kaede* transgenic animals showed that interstitial gut tissue is surrounded by PECs during convergence, appearing increasingly compartmentalized at later stages (Fig 5E, Fig S6A). Additionally, the holes seen in the nascent tube at late stages of convergence appeared filled with gut, supporting the conclusion that PECs are wrapping around the syncytial tissue in an asynchronous manner (Fig S6B). We saw the same compartmentalization in live *Sap:Kaede* animals, indicating that this was not an artefact caused by fixation or mounting (Fig S6C-D). After the tube had completely formed, gut tissue was cleared from the space between PECs, leaving an empty lumen in the new pharynx (Fig 5F). Whether this clearance occurs through resorption or ejection of gut material remains an open question, but this nevertheless represents an atypical mode of tubulogenesis in which the nascent tube is built around a different cell type.

Lastly, we asked when PECs epithelialized. aPSCs are mesenchymal in morphology (*36*), and we observed morphological changes during pharynx assembly consistent with a mesenchymal-to-epithelial transition (Fig 5G). We used two metrics for epithelialization: the adoption of a polarized cell morphology (visualized with the *EpiA:RFP* transgenic line) and the formation of apical cilia (visualized with immunofluorescence for β-tubulin), and saw that PECs epithelialized in an anterior-posterior gradient (Fig 5H). PECs closest to the anterior epidermis were the first to epithelialize, followed by connected posterior cells (Fig 5H). This epithelialization increased as pharynx regeneration proceeded but appeared asynchronous across individuals (Fig 5I). These data show that epithelialization proceeded in a directional manner rather than occurring simultaneously throughout the tube, a phenotype that resembles the previous finding that pharyngeal muscle emerges in an anterior-posterior sequence (Fig 5J, Fig S1B). We hypothesize that anterior contact between PECs and epidermis (established during the convergence stages (Fig 2G)) may serve as an organizational signal for maturation, although this remains speculative.

Altogether, we found that PECs wrap around the syncytial gut as they converged towards each other, epithelializing in an anterior-posterior manner. Following cluster convergence and PEC epithelialization, the trapped gut is cleared to reveal a new tube.

## Discussion

*De novo* pharynx regeneration in *Hofstenia miamia* requires progenitor cells to self-organize into a three-dimensional epithelial tube, creating a hollow organ inside an otherwise solid fragment. Our results show that *Hofstenia* solve this architectural challenge through a complex choreography involving both pharyngeal epithelial cells (PECs) and their neighboring tissues. PECs are recruited to the anterior end of each tail fragment, aggregating and expanding in area before being separated by a tissue rupture event. This anterior rupture is the culmination of multiple tissue movements, including epidermal invagination, muscle contraction, and gut displacement. Separated PECs subsequently migrate circumferentially towards each other, wrapping around the newly interstitial gut and epithelializing to form a tube. Each morphogenetic stage is associated with a distinct combination of molecular signals and physical events, yet the stages are sequentially linked and the output of each step creates the conditions for the next.

Most knowledge about organ morphogenesis comes from developmental studies, and this mechanism of *de novo* pharynx assembly – in which a central population of cells splits bilaterally before reconverging around a different tissue to form a tube – shares some similarities to mechanisms of organ formation across species. Convergence of bilateral populations is a common motif in organogenesis (e.g. cardiac tube fusion, gut tube formation), although these movements typically rely on the fusion of two separate populations rather than the reconvergence of displaced cells as seen here (*37–40*). This splitting of a single population into two bilateral clusters is less common; the closest analog may be the vertebrate eye field dividing into paired retinal primordia, although this process is driven by midline morphogen signaling rather than physical displacement of cells (*41*). These parallels suggest that the broad cellular movements we observe (splitting, converging) are utilized broadly to build organs across the animal tree of life, although the details and biological context may differ substantially across species.

We found that pharynx morphogenesis does not simply rely on PEC dynamics but is also affected by movements of neighboring tissues. Muscle appears to be the primary mechanical driver throughout this process, contracting and squeezing the fragment before causing anterior rupture. Our data suggest that the syncytial gut functions as a physical intermediate in this process, concentrating mechanical stress at the epidermis, although we have not directly tested this hypothesis in this paper. Muscle contraction has been implicated in tissue rupture in both cnidarians and planarians, although these have been linked to pressure regulation (*26*, *42*) and asexual reproduction (*27*) rather than organogenesis. The transverse cinching we see prior to rupture appears particularly similar to the waist formation that precedes fissioning in planarians (*27*) – two distinct morphogenetic outcomes that use a similar type of body contraction.

In addition to muscle contraction, pharynx regeneration in *Hofstenia* appears to rely on the properties of the gut. As a syncytial tissue, the gut behaves more like a continuous, deformable substrate than a population of individual cells. The subcellular anatomy of the gut remains understudied; the tissue contains many nuclei and vesicles (*17*), but it’s unclear whether an internal fluid-filled lumen exists or if the entire tissue shares a single cytoplasm. Muscle contraction displaces the gut anteriorly, perhaps capitalizing on the deformability of the tissue to generate force and rupture the epidermis. This same deformability may allow gut to be trapped by converging PECs and subsequently cleared during tube formation, withdrawing as a unit and yielding a lumen without having to generate an empty or fluid-filled cavity (*26*, *27*). The syncytial nature of the gut therefore appears to play a dual role in tube morphogenesis: first as a mechanical intermediate to create the anterior opening, and later as a transient, removable scaffold.

Collectively, our results show that atypical morphogenetic mechanisms drive pharynx regeneration during *Hofstenia* whole-body regeneration, working alongside progenitor recruitment to rebuild the missing organ. This work raises many new questions, opening myriad directions for future study. Notably, the mechanical events described here are supported by overlapping, yet indirect, evidence. Developing tools for direct biophysical measurements in *Hofstenia* is an exciting future direction that would allow the proposed model to be tested and quantified. The mechanism of gut clearance during lumen formation is currently unresolved, and improvements to live imaging will allow more detailed study of this syncytial organ and its dynamic role in regeneration. More broadly, this work establishes a detailed framework of pharynx morphogenesis, enabling future exploration into how mechanical events integrate with molecular cues during regeneration. Further investigation into the diverse biology of emerging model organisms will complement work in well-studied systems, and we suggest that whole-body regeneration presents a unique opportunity to expand our understanding of organ morphogenesis.

## Acknowledgments

We thank Ye Duan for assistance with the RNAseq analysis, Carlos Rivera-Lopez and Catriona Breen for critical reading of the manuscript, and all members of the Srivastava lab for feedback during the manuscript preparation process.

## Declaration of generative AI and AI-assisted technologies in the manuscript preparation process

During the preparation of this work, the authors used Claude (Sonnet 5.5) within the Harvard AI Sandbox to identify areas where clarity could be improved. The authors wrote all text, reviewed and edited the output, and take full responsibility for the content of the published article.

## Author contributions

Conceptualization: APK, MS Methodology: APK, VC Investigation: APK, VC Visualization: APK, VC Funding acquisition: APK, MS Project administration: APK, MS Supervision: APK, MS

Writing – original draft: APK

Writing – review & editing: APK, VC, MS

## Data, code, and materials availability

All data and materials are available in the main text or the supplementary materials. Any additional requests for resources or reagents should be directed to (and will be fulfilled by) Mansi Srivastava following publication.

## Materials and Methods

### Animal husbandry

*Hofstenia miamia* were reared in the lab, housed in plastic boxes filled with artificial sea water (ASW) (37 ppt, pH ∼7.7-8.0) within 21°C incubators. Adult worms mated freely with other worms in their boxes, laying embryos on the sides of each box. These embryos were collected, placed into petri dishes for development, and then raised in tanks following hatching. Juvenile worms were fed rotifers (Brachionus plicatilis, Reed Mariculture), and adult worms were fed brine shrimp (Artemia, Brine Shrimp Direct) twice a week. Transgenic lines (*EpiA:RFP* and *Sap:Kaede*) were previously generated within the lab (*15*) and raised identically to wild-type worms. Because expression of fluorescent transgenes varies across individuals, animals were screened for fluorescence at either the late embryo stage or immediately upon hatching.

### Amputations

Animals were placed in ethyl 3-aminobenzoate, methanesulfonic acid (“tricaine”, Thermo Fisher, AC118000100), diluting a 5 mg/mL stock solution in ASW to a final 1 mg/mL working concentration. Once animals stopped swimming, they were transversely amputated using a scalpel. Following amputation, tail fragments were transferred to a dish containing fresh ASW and washed twice to remove any residual tricaine. Fragments were then transferred to a 24-well plate containing ASW and allowed to regenerate until their designated time point.

### Fixation and sample preparation

To fix samples, animals were transferred to 12-well plates containing 4% paraformaldehyde (PFA) (Thomas Scientific, C993M31) in ASW and left for 1 hour at room temperature. Following fixation, animals were washed with PBST (PBS + 0.1% Triton-X-100) three times prior to downstream staining. For the transverse imaging in Fig. 2E and S3A, the anterior end of 4 dpa tail fragments was amputated immediately before fixation.

### Treatment with small molecule inhibitors

To inhibit MEK/ERK signaling, the inhibitor U0126 (Millipore Sigma, 662005) was resuspended in DMSO to make a 25mM stock solution. This solution was further diluted in artificial sea water (ASW) to a working concentration of 10uM. Control animals received an identical volume of DMSO as MEKi-treated animals. To block muscle contraction, a 5 mg/mL stock solution of tricaine was diluted to 0.42mg/mL (1:12) in ASW for experimental use. All inhibitor experiments were carried out in 24-well plates, with 1 mL of solution in each well. For time courses that spanned multiple days, animals were transferred to fresh solution every 24 hours.

### Fluorescent *in situ* hybridization

Fixed samples (in PBST) were transferred to plastic baskets with a mesh bottom and placed in 24-well plates, using 800 μL of solution in each well. Animals were permeabilized in a proteinase K solution (0.1% SDS, 1 μL/10 mL ProK in PBST) for 10 minutes, fixed with 4% PFA in PBST for 10 minutes, then washed twice in PBST for 5 minutes each. Baskets were then transferred to a 1:1 PBST:PreHyb solution for 10 minutes before incubation in PreHyb solution (50% deionized formamide, 25% 20X SSC, 0.05% 10% Tween-20, 1mg/mL yeast tRNA, 20% MilliQ water) for 2 hours in a 56°C hybridization oven. Samples were then transferred to Hyb solution (50% DI formamide, 25% 20X SSC, 0.05% 10% Tween-20, 1 mg/mL yeast tRNA, 10% 50% dextran sulfate, 10% water) containing riboprobes and left overnight. On the second day, samples were washed in an SSC series in the hybridization oven, 30 minutes per condition: PreHyb x2, 1:1 PreHyb:2X SSCT x2, 2X SSCT (2X SSC with 0.1% TritonX-100) x2, 0.2X SSCT (0.2X SSC with 0.1% TritonX-100) x2). All subsequent steps occurred using an orbital shaker. Samples were transferred to PBST (2x 5 minutes), placed in blocking solution (5% horse serum and 5% casein in PBST) for 1 hour, then incubated with anti-Digoxigenin-POD (1:1500 dilution; Roche, 11633716001) in blocking solution overnight at 4°C. On the third day, samples were washed with PBST (6x 20 minutes), incubated in tyramide buffer (1.1688g/mL NaCl, 6.18mg/mL boric acid, filled with water and adjusted pH to 8.5) for 10 minutes, then moved to development solution (1:1000 rhodamine, 1:1000 IPBA 20mg/mL stock, 1:10,000 H_2_O_2_ in tyramide buffer) for 10 minutes. For single FISH, samples were washed 3 times in PBST, incubated in 1:500 Hoechst for 90 minutes to label nuclei, and subsequently mounted onto glass slides. For double FISH, samples were washed with PBST (6x 20 minutes) and then moved to 1% sodium azide in PBST for 1.5 hours to inactivate the tyramide. Samples were then washed once more in PBST (6x 20 minutes), transferred to blocking solution for 2 hours, then incubated with anti-Fluorescein-POD (1:2000 dilution; Roche, 11426346910) in blocking solution overnight at 4°C. On the fourth day, samples were washed with PBST (6x 20 minutes), incubated in tyramide buffer for 10 minutes, then moved to development solution (1:500 fluorescein, 1:1000 IPBA, 1:10,000 H_2_O_2_ in tyramide buffer) for 10 minutes. The development reaction was stopped with 3x 5 minute PBST washes, samples were stained with Hoechst for 90 minutes, then mounted onto glass slides using Prolong Glass Antifade Mountant (ThermoFisher, P36980). The riboprobes probes *phar*, *sFRP-1,* and *piwi-1* were all previously generated and published (*5*, *21*).

### Immunofluorescence

All steps were carried out using an orbital shaker, and samples were kept in mesh-bottom baskets in 24-well plates (800 μl of solution per well). Fixed samples were moved from PBST to blocking solution (10% goat serum (Thermo Fisher, 16210072) in PBST) and incubated for 1 hour on an orbital shaker at room temperature. Samples were then moved to blocking solution containing primary antibody and kept at 4°C for two nights. Following this primary incubation, samples were washed with PBST (6x 20 minutes), placed again in blocking solution for 1 hour at room temperature, then incubated in secondary antibody (1:800) (Thermo Fisher, A-11011) in blocking solution overnight at 4°C. The next day, samples were washed with PBST (6x 20 minutes) and stained with Hoechst (1:500, Invitrogen, H3570) for 90 minutes at room temperature to label nuclei. Finally, all samples were mounted on double cover slips using Prolong Glass Antifade Mountant (ThermoFisher, P36980). Antibodies used: custom *Hofstenia miamia* Tropomyosin (1µg/mL) (*4*), anti-phospho-Histone H3 (Ser10) antibody (1:1000) (Sigma-Aldrich, 06-570), SiR-actin (1:1000) (Cytoskeleton, CY-SC001), and anti-pERK1/2 (1:100) (Cell Signaling Technology, 4370).

### Compression assay

To determine whether a stereotyped weak spot emerged at the anterior end prior to rupture, we amputated animals and allowed tail fragments to regenerate for 3-6 days, collecting and fixing animals every 8 hours during that window. Live animals were placed on a microscopy slide in a drop of ASW and covered with a cover slip with clay feet. The cover slip was slowly pressed on all four corners using fingertips, watching the animal down the eyepiece to annotate which part of the epidermis ruptured first. Ruptures were annotated based on anatomical location: anterior left/right, anterior center, posterior left/right, posterior center, or dorsal center (always through the dorsal epidermis surrounding the gut). A ‘uniform’ score indicated that the gut started emerging from multiple parts of the body simultaneously. Uncut animals overwhelmingly showed a uniform phenotype; the remaining ∼30% ruptured at the posterior end. Each time point had n=24 animals.

### Imaging of muscle dynamics in regenerating worms

We imaged regenerating tail fragments at regular intervals through one week of regeneration. Specifically, we imaged 18 worms for 1hr every day from 1 to 6dpa, with two recording sessions on days 4 and 5. All worms were placed in individual wells of a 6-well plate and imaged at 5Hz under infrared (850nm) uniform illumination using Basler ACE2 machine vision cameras. Using an image analysis pipeline developed with Claude Fable and Opus, we segmented worms in each well across all frames, applied a series of quality-control filters to exclude frames with poor or no segmentation, frames in which the worms were too close to the wall of the well, and videos in which segmentation was assigned low confidence. Next, we identified the longest line segment captured within the segmented worm in each frame, and we recorded the length of this segment through time in each recording. We reasoned that this segment represented the worm’s anterior-posterior (A-P) axis and was therefore a good proxy for changes in body length. Manual inspection of segmentation and the position of the line segments allowed us to confirm that the length of the worm was accurately captured in most post-filtering frames.

We then analyzed the dynamics of change in the length of each worm’s A-P axis. Peak-calling on the length traces identified length-change events in which worms elongated or contracted. We found that these peaks were generally robust to technical choices at multiple steps in the analysis, (*e.g.* whether peaks were called based on changes in raw length, the difference in length from a rolling-median, or more generally in how aggressively sections of a recording were excluded based on varying quality control annotations (described above)). We analyzed each event, focusing on how the mean amplitude and number of events varied over the course of regeneration.

### High-resolution live imaging of regenerating animals

Unrestrained animals were placed into a 6cm dish filled with ASW and imaged in short intervals. Long-term imaging of animals at this resolution was not feasible due to the animals’ movement outside of the field of view; animals were therefore manually re-centered with a pipette for non-continuous imaging. Videos were captured on a Leica KL300 dissection microscope fitted with an iPhone 14 camera mount (LabCam, 42039908139187) or Amscope digital camera (HD205-WU).

### Confocal imaging

Fixed samples were imaged using a Leica DMI SP8 inverted confocal microscope, equipped with Leica Application Suite software (3.5.27). For lower-magnification imaging, 10x/0.25 (dry) or 20x/0.75 (dry) objectives were used; for high-resolution imaging, a 63x/1.4 (oil) objective was used. Images were lightly post-processed using ImageJ/FIJI software.

For live imaging, transgenic animals were anesthetized in 0.5mg/mL tricaine in ASW for 30 minutes, then mounted onto a slide containing a drop of 2% methylcellulose in ASW. Residual ASW was removed to embed the animals in methylcellulose, then a cover slip with clay feet was placed on top to slightly compress the animals. Animals were immediately imaged using the Leica DMI SP8 inverted confocal microscope and rescued into fresh ASW within an hour.

### RNA extraction and bulk RNA sequencing

Anterior regions of 7 dpa tail fragments (48 animals per condition, treated from 5-7 dpa with either DMSO or U1026) were amputated, and RNA was extracted using Trizol (ThermoFisher, 15596026). Total RNA was submitted to Plasmidsaurus for 3’ end single-end RNA sequencing. Adapter sequences and low-quality bases were trimmed using Cutadapt/1.4 with parameters -q 10 -m 15 -e 0.1, retaining reads at least 15 nucleotides long. To remove contaminating RNAs, trimmed reads were aligned to an index containing *Hofstenia miamia* ribosomal RNAs, tRNAs, and other non-coding RNAs curated from RNAcentral v22.0 using Bowtie2/2.5.0 with parameters -L 15 -i S,1,1.15, and only un-mapped reads were retained for subsequent analysis. The retained reads were aligned to the *H. miamia* PacBio genome by STAR/2.7.0a with parameter --outFilterMultimapNmax 10. Alignments were sorted by read name using SAMtools/1.16.1, and PCR duplicates were removed by UMI_tools/1.1.2 with –method unique, which extracts unique molecular identifiers (UMI) from read names. Deduplicated alignments were then sorted by genomic coordinate and indexed by SAMtools. Gene-level counts were quantified using featureCounts under Subread/1.6.2 package with parameters -s 1 -O –fraction -t exon and the reference genome annotation and reads per million reads (RPM) were calculated. Only uniquely mapped reads were used for differential expression (DE) analysis, with reads overlapping multiple genes assigned fractionally. For each pairwise comparison, genes with a maximum count below 10 across the included samples were excluded, and counts were converted to integers before analysis using DESeq2 with the design formula ∼ condition and otherwise default settings. Genes with an absolute log2 ≥ 1 and an adjusted P <0.05 were considered differentially expressed. Raw and normalized reads, as well as DE results are included in Data S3.

### Image analysis and quantifications

#### pH3 levels during regeneration and pH3/piwi-1 co-localization

To quantify the number of mitotic cells in regenerating tail fragments, we assessed the number of mitotic cells as previously described (*22*). Briefly, we took 20x confocal z-stacks (1µm between z-slices) of the anterior region of n=10 animals per time point. Each animal had been stained for *piwi-1* FISH and pH3 immunofluorescence. For each animal, we measured the total area of the region (in µm^2^) using FIJI, then thresholded the pH3 channel and used the Analyze Particles function (particle sizes 10-infinity) to quantify the number of pH3^+^ cells in each region. This number was normalized to the area to get the relative number of mitotic cells per mm^2^. To determine the co-localization of pH3 and *piwi-1,* we manually scored each pH3^+^ cell for overlapping or immediately adjacent (±1 z-slice) *piwi-1* signal. Adjacent *piwi-1* signal was included as double positive because pH3 labels nuclei and *piwi-1* transcripts are often found perinuclearly. This scoring was performed on individual slices, as maximum intensity projections create misleading co-localizations.

#### Morphometrics

To quantify the morphological characteristics of regenerating pharynges, we performed *phar* FISH on animals from 3-7 days post-amputation. Each image’s nuclear channel (Hoechst staining) was used to obtain a whole-fragment mask and used to normalize pharynges across different size animals. Relative area (pharynx area/fragment area), relative width (relative width/pharynx width), aspect ratio (major/minor axis of pharynx or body), circularity (4π* area/perimeter^2^) were all measured by segmenting the pharynx and the fragment in ImageJ.

#### Anterior-posterior and mediolateral axis mapping

Anterior-posterior and mediolateral spread required manual tracing of the anterior-posterior axis, as many fragments were mounted imperfectly and automated functions were unreliable. Manual points were placed from head to tail along the AP axis using the Hoechst nuclear channel as a reference, aiming for the midpoint of each segment. These points went through a smoothing spline to create a midline for each animal, then normalized to a range of 0 (posterior) to 1 (anterior). The local body half width was measured at 40 points along the midline, running rays perpendicular to the tangent until the edge of the fragment was reached. Pharynges were segmented and their spread measured both along the body axis (AP spread) and across it (ML spread); the mean of each measurement was used for quantification. Analysis was implemented in Python 3.12 using standard packages (numpy, scipy, scikit-image, pandas, matplotlib; .lif files read via readlif).

#### Spatial pixel density plots

For each animal, the pharynx (marked by *phar* FISH) was thresholded and segmented to obtain a mask. The anterior-posterior midline was manually traced (see above). Every pixel belonging to the segmented pharynx was assigned a mediolateral (ML) coordinate: the perpendicular distance from the nearest midline point, divided by the local half-width of the body perpendicular to the midline at that position. Pixels were pooled within each morphotype, giving equal weight per animal (weight = 1 / n pixels for that animal) to prevent a larger or higher-resolution pharynx from outweighing a smaller one. A one-dimensional Gaussian kernel density estimate (KDE) was used to visualize the pooled, weighted distributions for each morphotype. Using the same manual traced axis, the outer boundary of each segmented pharynx was isolated as a polygon and mapped onto normalized AP and ML coordinates. Each outline was drawn was a translucent filled polygon, overlaying multiple outlines onto one shared graph to show consistencies in shape while maintaining individual differences. Analysis was implemented in Python 3.12 (numpy, scipy, scikit-image, pandas, matplotlib; .lif files read via the readlif package).

#### Classification of pharynx morphotypes

To define the pharyngeal morphotypes, we manually scored *n*=100 animals per time point using *phar* FISH to label the pharynx. These 100 animals were pooled across 6-8 independent experiments. The key determinants for classifying morphotypes were: AP spread/aspect ratio (primarily used to differentiate between circular and linear aggregates), mediolateral spread, space between two clusters that did not contain *phar*+ cells (to distinguish between bilateral and converging), and the presence of discrete holes within a 3D structure (to separate converging pharynges compared to tubes). These morphological characteristics were bounded by two clear factors that determined the beginning and end: size (aggregates were clearly the smallest, whereas tubes were the largest) and time (every animal began with a circular aggregate and ended with a tube).

#### Correlation between width of anterior opening and distance between PEC clusters

We used the Measure function in FIJI to determine the distance between the epidermal opening and the distance between bilateral PEC clusters in µm. To ensure consistency, only bilateral-stage animals stained with SiR-actin (which labels both the epidermis and PECs) were used for this quantification. Values were imported to GraphPad Prism and a simple linear regression was used for R^2^ analysis.

#### Correlation between bilateral PEC clusters in the same animal

We used the Measure function in FIJI to determine the area and length of bilateral clusters within each animal. Values were imported to GraphPad Prism and a simple linear regression was used for R^2^ analysis of each variable.

#### Epithelialization

To quantify epithelialization, we stained *EpiA:RFP* animals from 4-7 dpa with bTub (to label cilia) and SiR-actin (to label the mesenchymal regions). Cilia emerge in an anterior-posterior gradient; we therefore measured the distance of ciliation (bTub+ signal) using FIJI’s Measure function and normalized it to the total AP length of each pharynx (*EpiRFP* and/or SiR-actin signal).

### Use of Large Language Models

During the preparation of this manuscript, Large Language Models (Claude Opus and Fable by Anthropic, https://claude.ai/, and GPT6 by OpenAI) were used to assist with writing code for data analysis. Specifically, Claude and GPT6 were used in combination for the live imaging muscle analysis, and Claude was used for the spatial density plots and axis measurements. All outputs were critically reviewed and edited, and the authors take full responsibility for the final content.

