## Supplemental Figures for "Tissue rupture and atypical tubulogenesis coordinate *de novo* organ regeneration"

Corresponding authors: allisonkann@fas.harvard.edu; mansi@oeb.harvard.edu


**The PDF file includes:**

Figs. S1 to S6

**Other Supplementary Materials for this manuscript include the following:**

Movies S1 to S8
Data S1 to S3

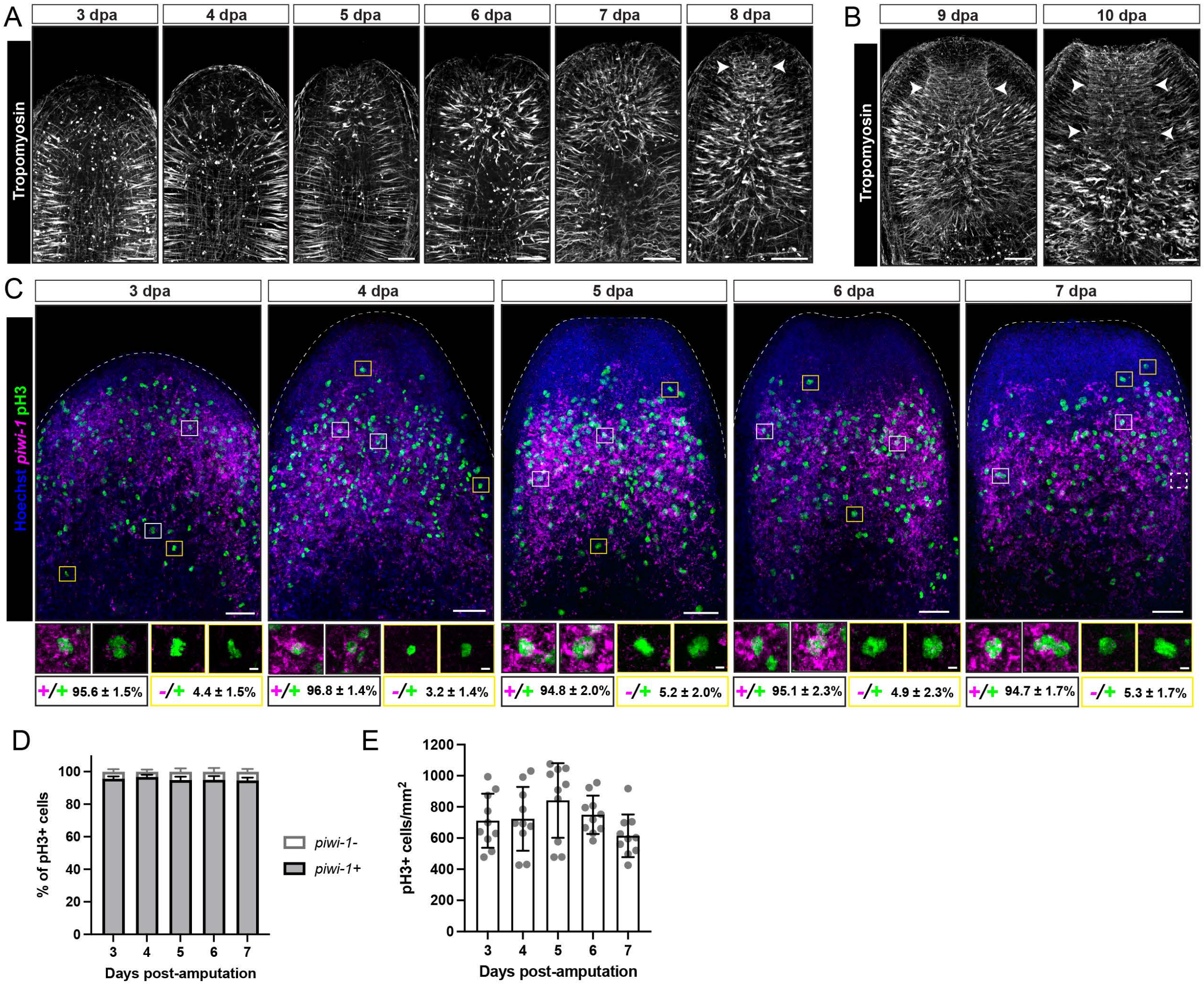



**Fig. S1. Anterior regeneration involves muscle organization and proliferation within the stem cell population.**

**(A-B)** Representative images of anterior muscle regeneration using immunofluorescence staining for tropomyosin (custom Hofstenia antibody). Arrowheads indicate the emergence of rings of pharyngeal muscle at late time points. **(C-E)** Representative images (C) and quantification (D-E) of pH3+ mitotic cells within the stem cell population (labeled with *piwi-1* expression) during pharyngeal regeneration. Insets show *piwi-1*$^+$/pH3$^+$ (white box) or *piwi-1*$^-$/pH3$^+$ (yellow box) cells and the percentage of each population. Error bars represent Mean ± SD in all graphs. All images are representative of at least 3 independent experiments, n=10 animals per time point (C-E). Scale bars: 50µm (A, B, C), 10µm (C, insets)

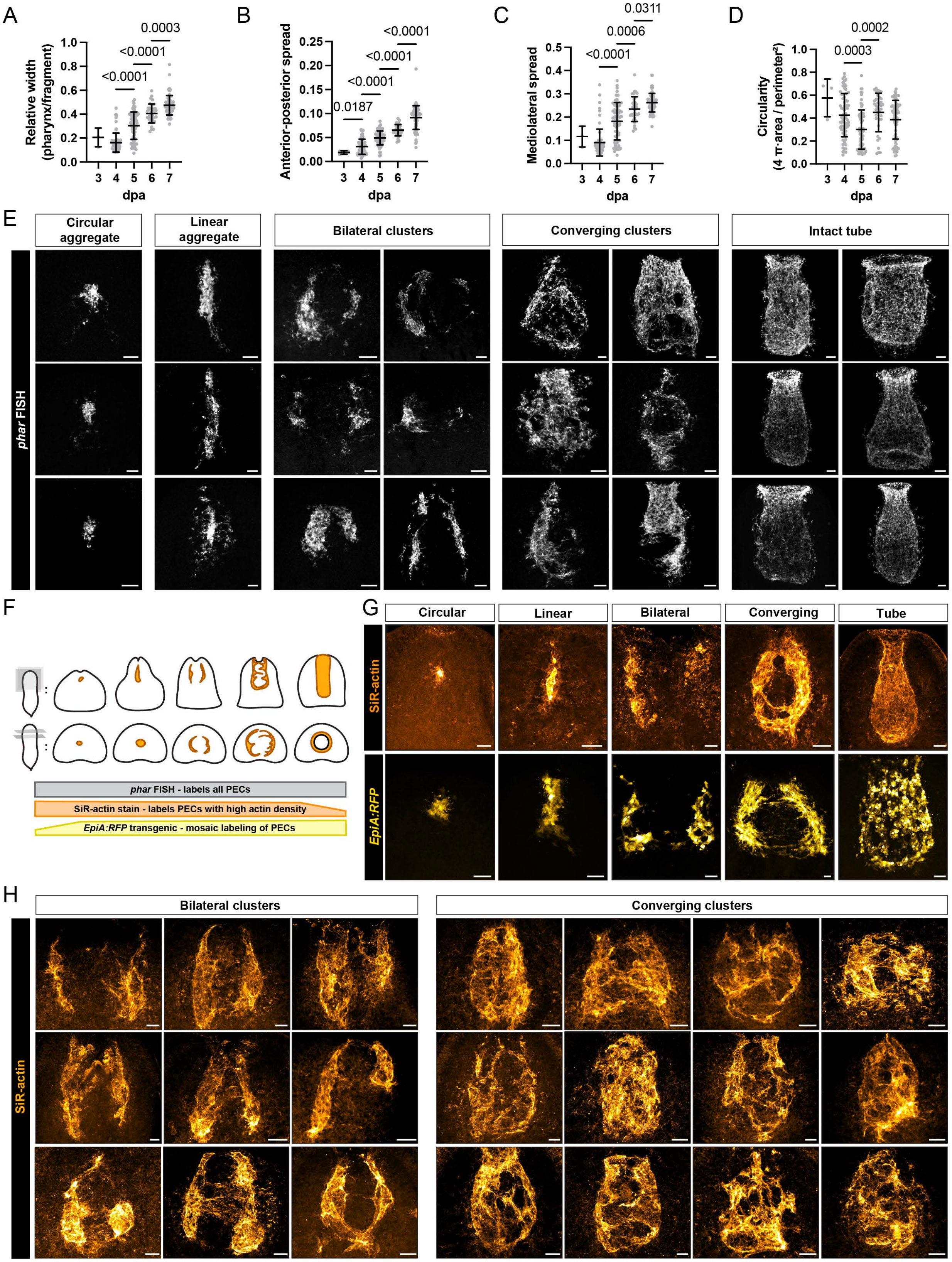

A
Relative width (pharynx/fragment)
1.0
0.8
0.6
0.4
0.2
0.0
<0.0001
<0.0001
0.0003
3 4 5 6 7
dpa
B
Anterior-posterior spread
0.25
0.20
0.15
0.10
0.05
0.00
0.0187
<0.0001
<0.0001
<0.0001
3 4 5 6 7
dpa
C
Mediolateral spread
0.5
0.4
0.3
0.2
0.1
0.0
<0.0001
0.0006
0.0311
3 4 5 6 7
dpa
D
Circularity
(4 π·area / perimeter²)
1.0
0.8
0.6
0.4
0.2
0.0
0.0003
0.0002
3 4 5 6 7
dpa
E
Circular aggregate
Linear aggregate
Bilateral clusters
Converging clusters
Intact tube
*phar* FISH
F
:
:
*phar* FISH - labels all PECs
SiR-actin stain - labels PECs with high actin density
*EpiA:RFP* transgenic - mosaic labeling of PECs
G
Circular
Linear
Bilateral
Converging
Tube
SiR-actin
*EpiA:RFP*
H
Bilateral clusters
Converging clusters
SiR-actin

**Fig. S2. Intermediate steps in pharynx regeneration follow a consistent morphological trajectory despite temporal variability.**

**(A-D)** Quantification of pharyngeal relative width (A), anterior-posterior spread (B), mediolateral spread (C), and circularity (D) between 3-7 days post-amputation (dpa). **(E)** Representative images of *phar* fluorescent *in situ* hybridization (FISH) showing heterogeneity within morphotypes during pharynx regeneration. **(F-G)** Morphotypes can be detected using both the SiR-actin dye and the *EpiA:RFP* transgenic line. **(H)** Representative images of SiR-actin staining showing variability within bilateral and converging clusters. All images are representative of at least 4 independent experiments; data represent n=75 (A-D) animals per time point (null values at 3 dpa were not plotted). Analyses by one-way ANOVA with multiple comparisons; error bars represent Mean ± SD in all graphs. Raw values are provided within Source Data file. Scale bars: 25µm.

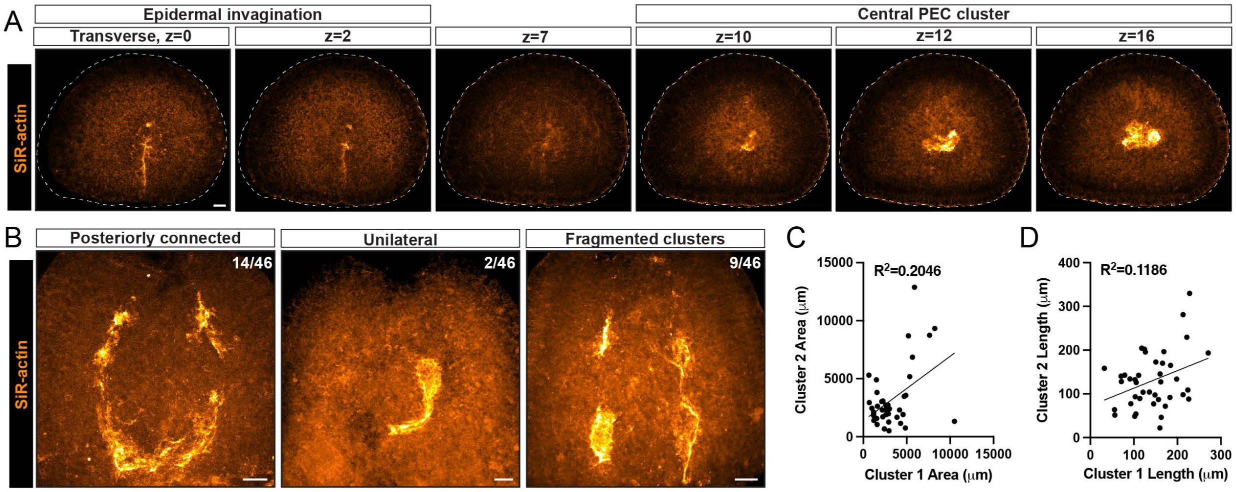



**Fig. S3. Epidermal invagination precedes the appearance of heterogeneous bilateral PEC clusters.**

**(A)** Single z-slices through a transversely mounted tail fragment, showing an epidermal invagination at the most anterior end (z=0-2) and the central aggregate of pharyngeal epithelial cells (PECs) directly interior to the invagination (z=10-16). **(B)** Representative images of diverse bilateral morphologies, showing examples of clusters that are posteriorly connected, unilateral, or fragmented. Top right corner indicates frequency of each phenotype (numbers are individual animals). **(C-D)** Scatterplots showing the correlation between cluster area (C) and length (D) within each animal. Analyses by linear regression; n=41 animals (C-D). Scale bars: 25µm (A, B).

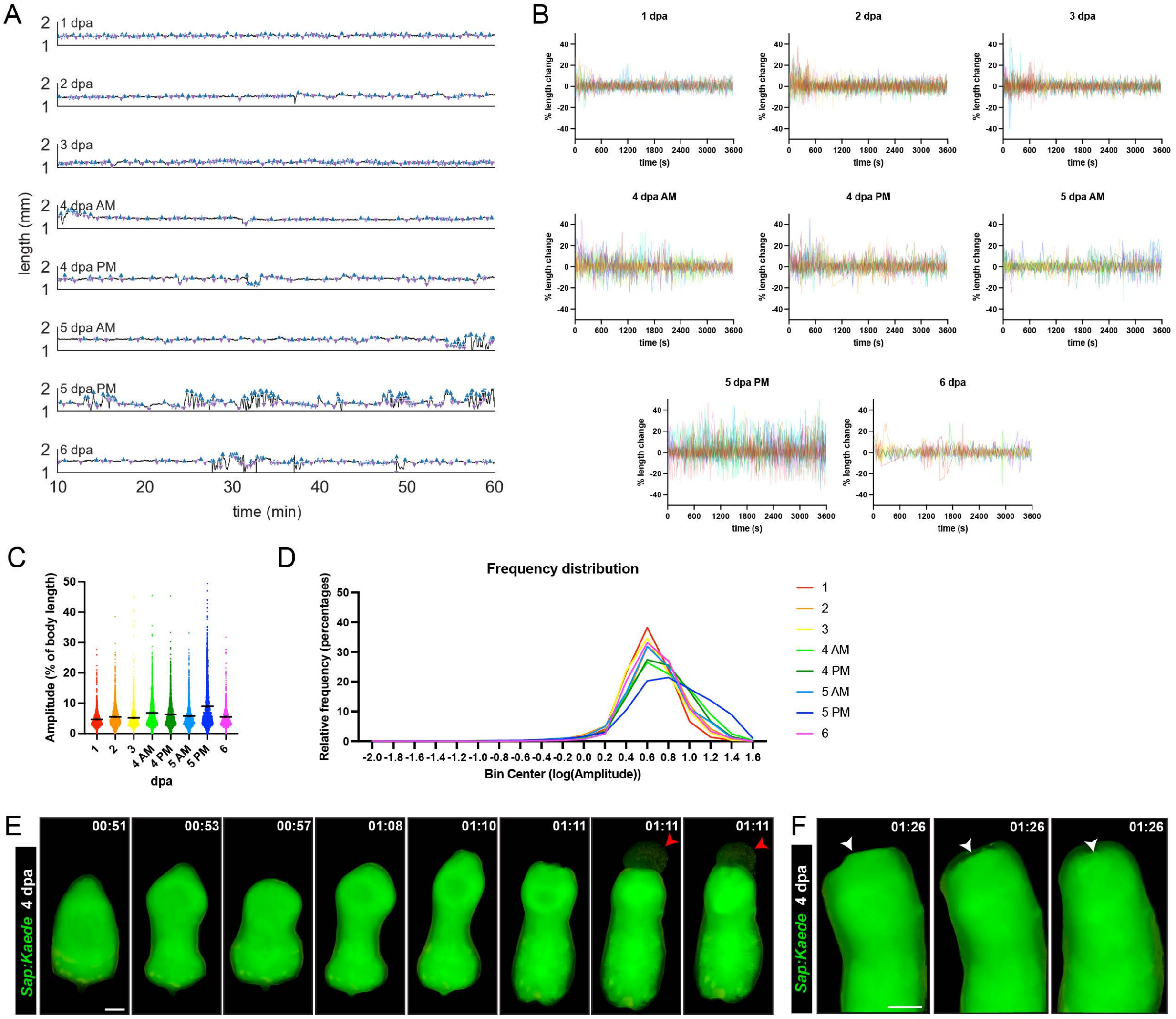



**Fig S4. Live imaging shows increasing movement during regeneration, culminating in the expulsion of gut out of the anterior epidermis.**

**(A)** Event traces of the same animal across all time points. Movements are quantified as changes in overall length (in mm), with elongation (blue triangles) and contraction (purple triangles) events apparent over time. **(B)** Overlaid traces of all animals across time points, quantifying changes in movement as percent length change. **(C)** All events per time point, measured as percent length changes. **(D)** Frequency distribution plot showing a slight shift in distribution across time points. Bins were determined by log-shifting the amplitude (% length change) values. Raw values are provided in Data S2 file. **(E)** Screenshots of Movie S4 showing body contractions and anterior rupture (red arrowheads indicate expelled debris). **(F)** Screenshots of Movie S4 showing central redistribution of gut (arrowheads) immediately after rupture. Scale bars: 100µm.

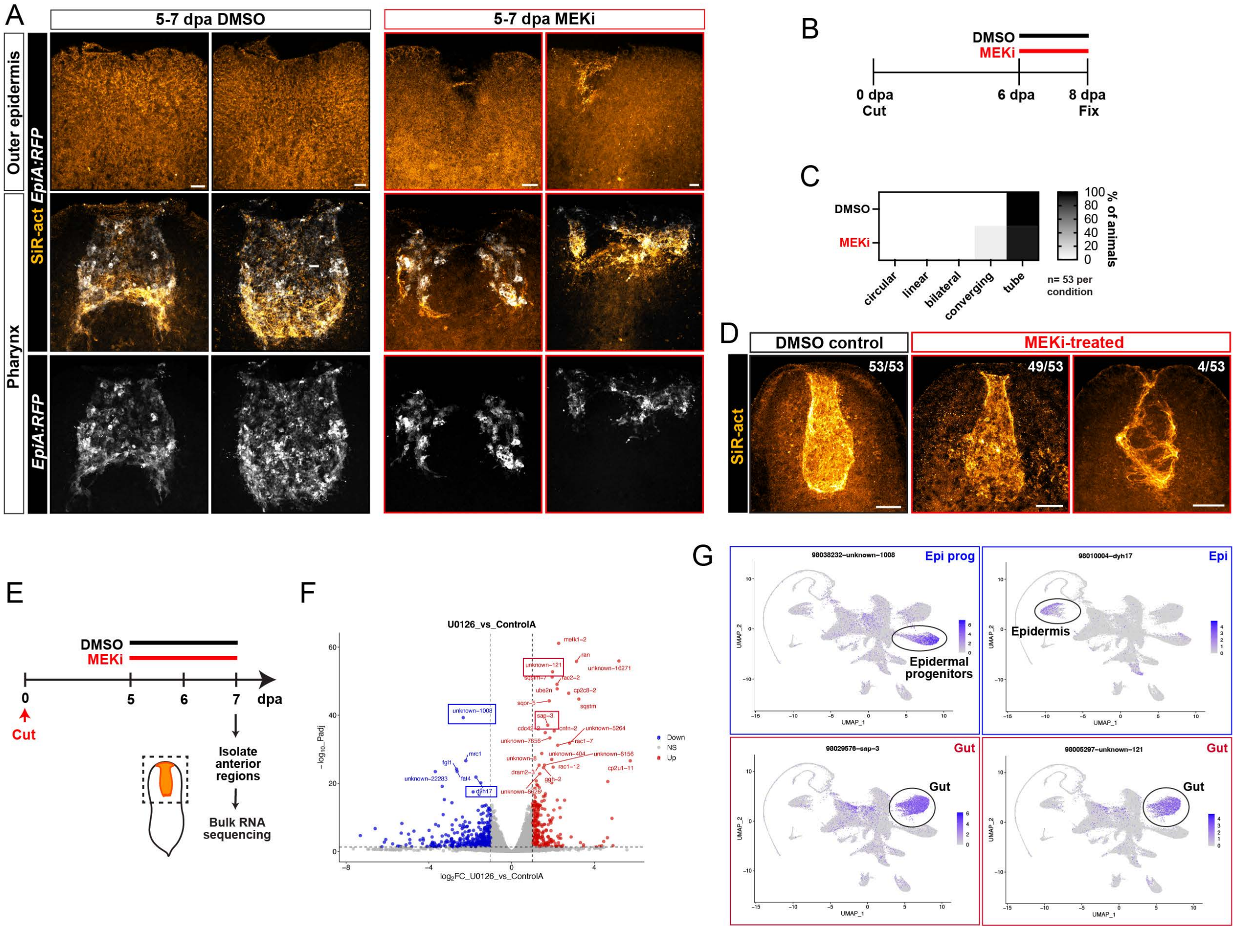


**Fig. S5. Pharyngeal epithelial cells converge around interstitial gut in a temporally specific, MEK-dependent manner.**

**(A)** Representative images of animals treated with DMSO or U0126 (MEKi) from 5-7 days post-amputation (dpa). **(B)** Schematic of late MEK inhibition, with regenerating tail fragments incubated in DMSO or MEKi from 6-8 dpa. **(C-D)** Heatmap (C) and representative images (D) showing phenotypes in DMSO vs MEKi-treated tail fragments at 8dpa. **(E)** Schematic of bulk RNA sequencing workflow following incubation in DMSO or MEKi from 5-7 days post-amputation. **(F)** Volcano plot showing differentially expressed genes in MEKi-treated animals compared to DMSO controls. **(G)** UMAP projections of selected down-regulated (blue) and up-regulated (red) genes onto existing single-cell sequencing datasets (*4*), with cell types annotated in the top right corners. All images are representative of at least three independent experiments; data represent n=53 animals per condition (C-D). Scale bars: 25µm (A), 50µm (D).

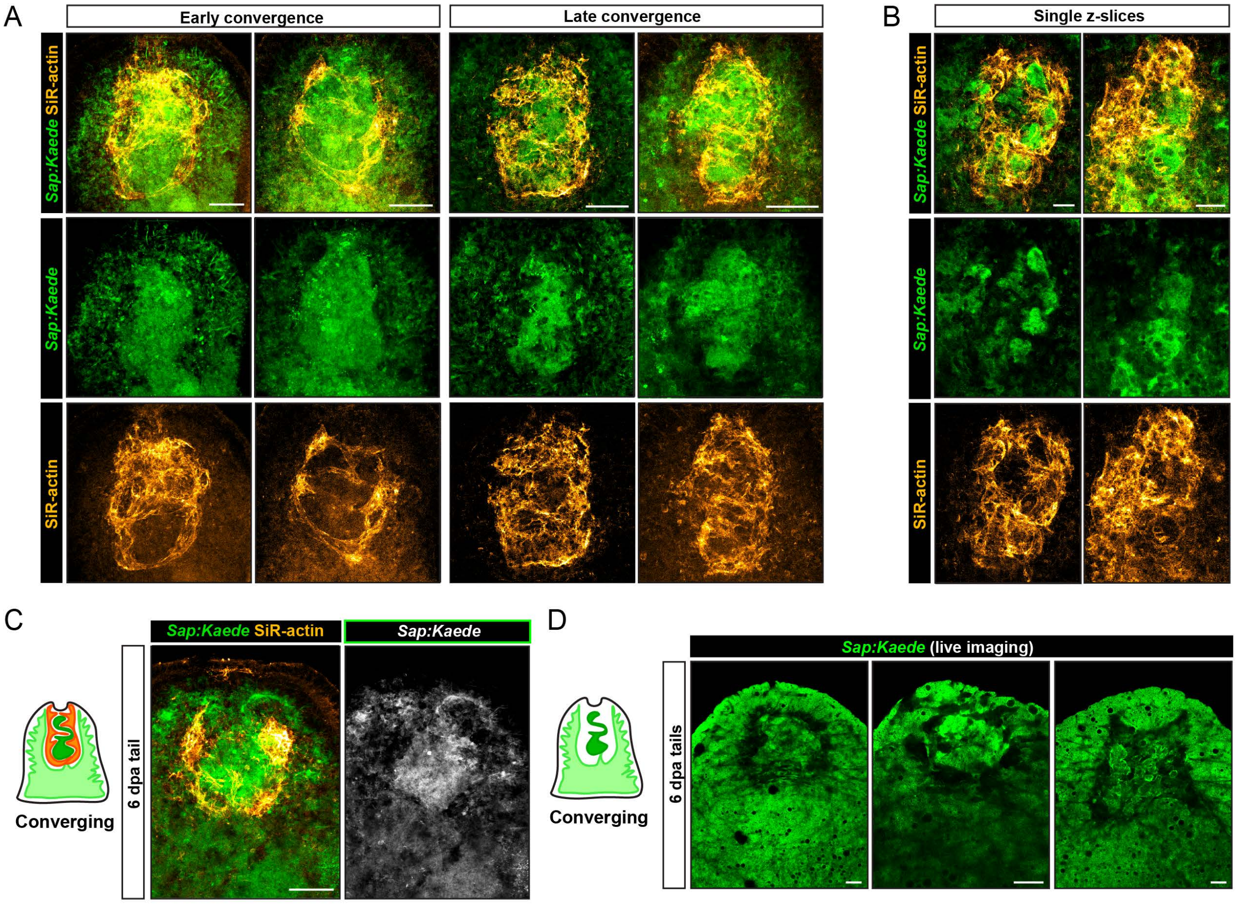



**Fig. S6. The syncytial gut is wrapped by pharyngeal epithelial cells during convergence.**
**(A)** Representative images showing gut (*Sap:Kaede*, green) and PEC (SiR-actin, orange) distribution across early and late convergence. Confocal z-stacks through the pharynx were merged into maximum intensity projections. **(B)** Single z-slice confocal images showing the presence of gut in the gaps present within converging pharynges. **(C-D)** Schematics and representative images showing trapped interstitial gut in fixed (C) and live (D) 6dpa *Sap:Kaede* transgenic tail fragments. Scale bars: 50µm (A, C-D), 20µm (B).

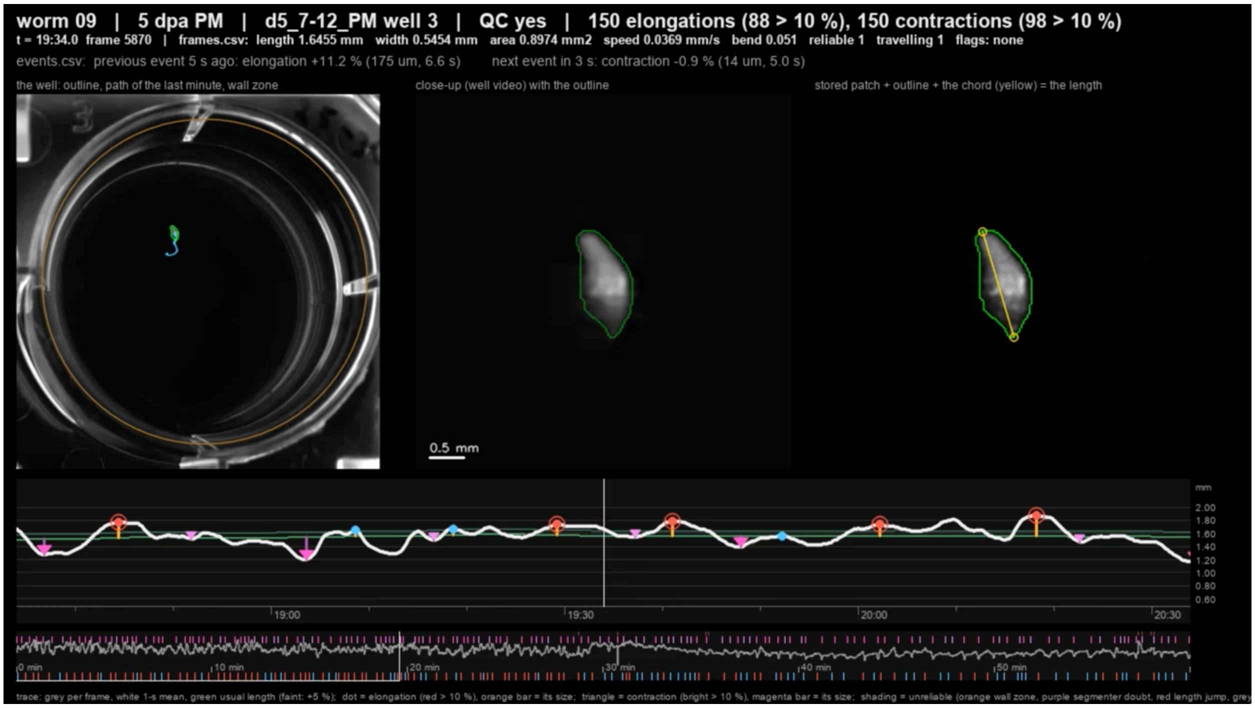


**Movie S1. Contraction and elongation analysis of regenerating tail fragments.**

Workflow for contraction and elongation analysis. Left video shows the well (yellow circle), segmenting the animal (green) and tracking its movement over the last minute (blue line). Middle video shows a close-up view of the worm over time (outline in green), centered for consistency. Right video shows the worm after background subtraction (outline in green) and the length of the anterior-posterior axis (yellow). Changes in AP length were tracked over time and the trace is present at the bottom of the video. Red and blue indicate elongation events (red are large, blue are small), pink marks contractions. The upper trace is a rolling, zoomed-in version that continues through the video, and the bottom trace covers the entire hour of imaging.

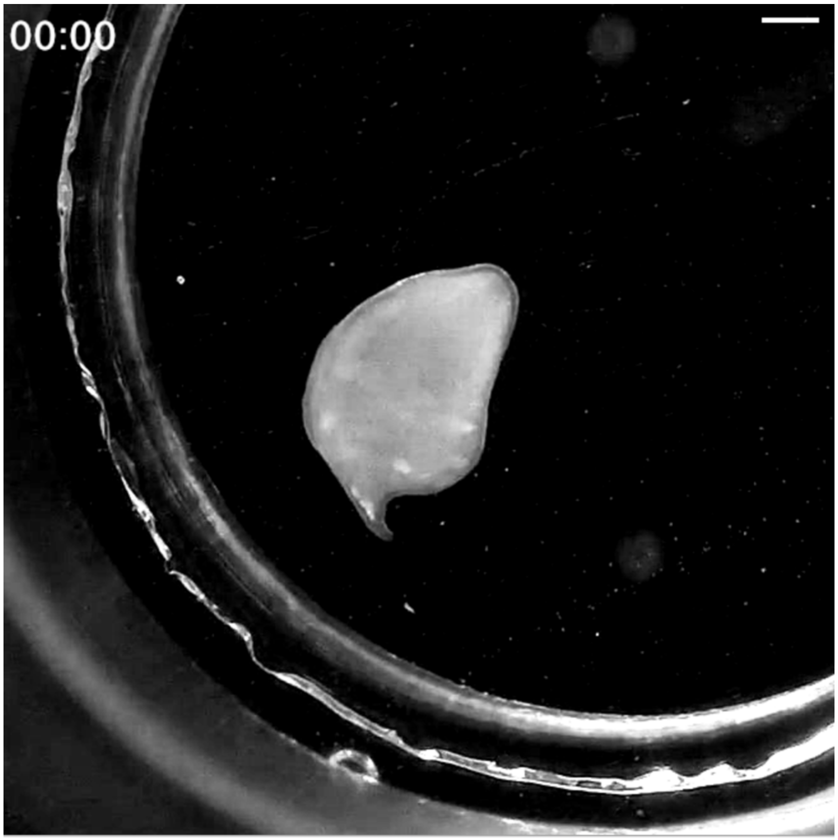


**Movie S2. Animals display repeated body contractions and elongations at 4 dpa, exacerbating the epidermal invagination.**

A 4dpa tail fragment shows repeated movements along the anterior-posterior axis. Scale bar: 100µm.

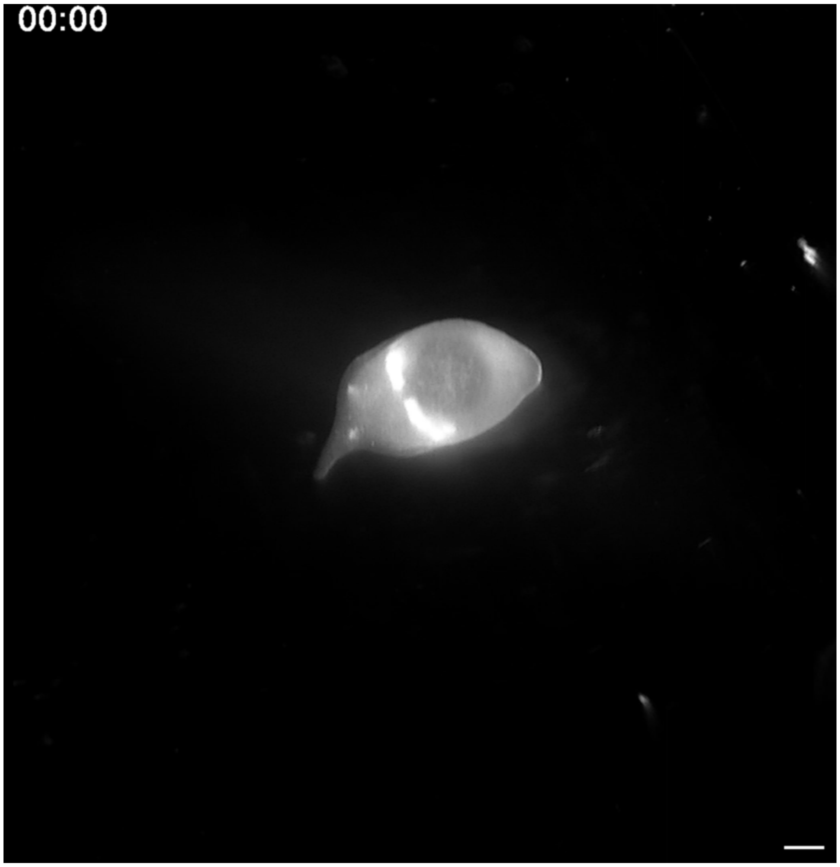


**Movie S3. Animals displayed an anterior rupture at 5 dpa, following body contractions and waist cinching.**
A 5 dpa tail fragment undergoing anterior rupture. Scale bar: 100µm.

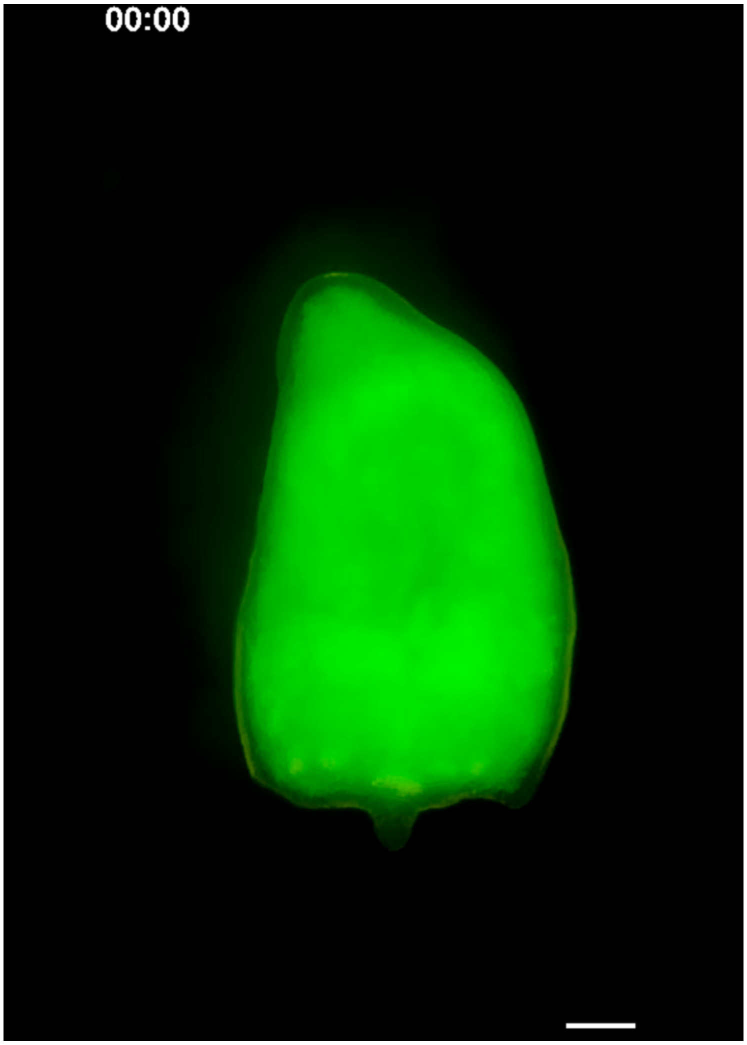


**Movie S4. Gut transgenic animals (*Sap:Kaede*) show anterior rupture, expulsion of debris, and reorganization of gut at the midline following rupture.**
A 4 dpa *Sap:Kaede* tail fragment undergoing anterior rupture. Scale bar: 100μm.

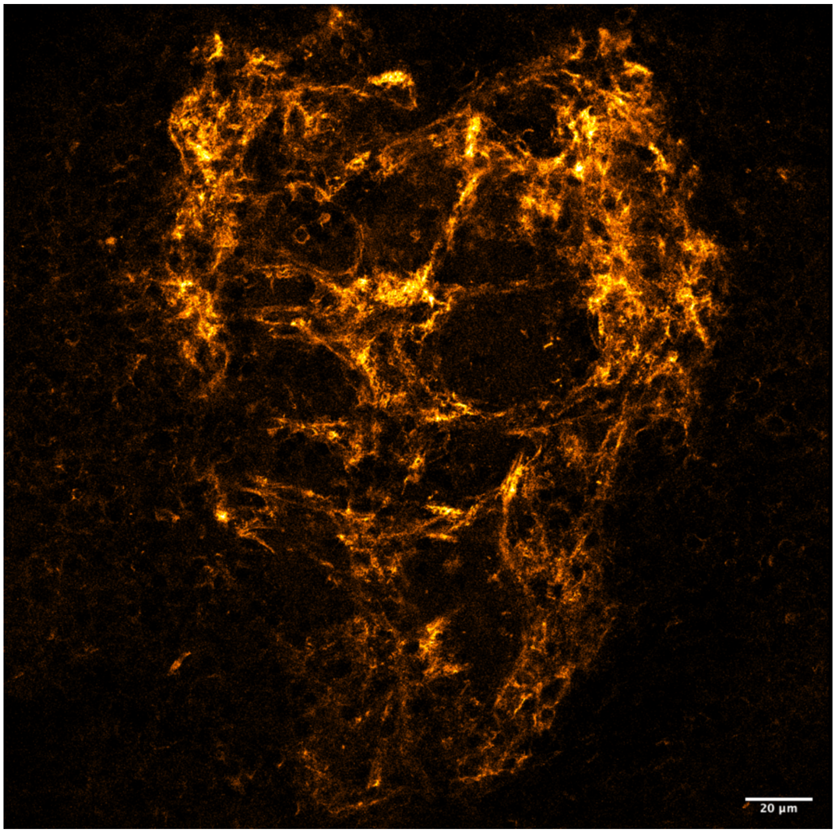


**Movie S5. Early stages of pharyngeal convergence show discontinuity in 3-D.**
A confocal z-stack (distance between slices = 0.5 µm) of a pharynx in early convergence. Scale bar: 20µm.

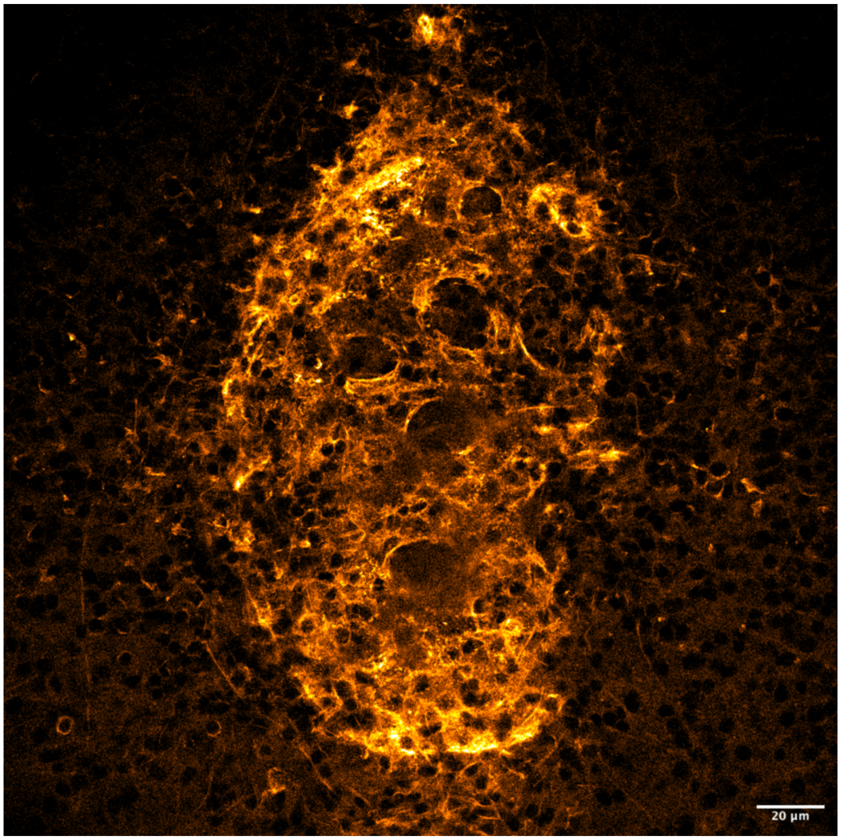


**Movie S6. Late stages of pharyngeal convergence show the beginnings of a tube-like structure despite holes in the outer layers.**

A confocal z-stack (distance between slices = 0.5 µm) of a pharynx in late convergence. Scale bar: 20µm.

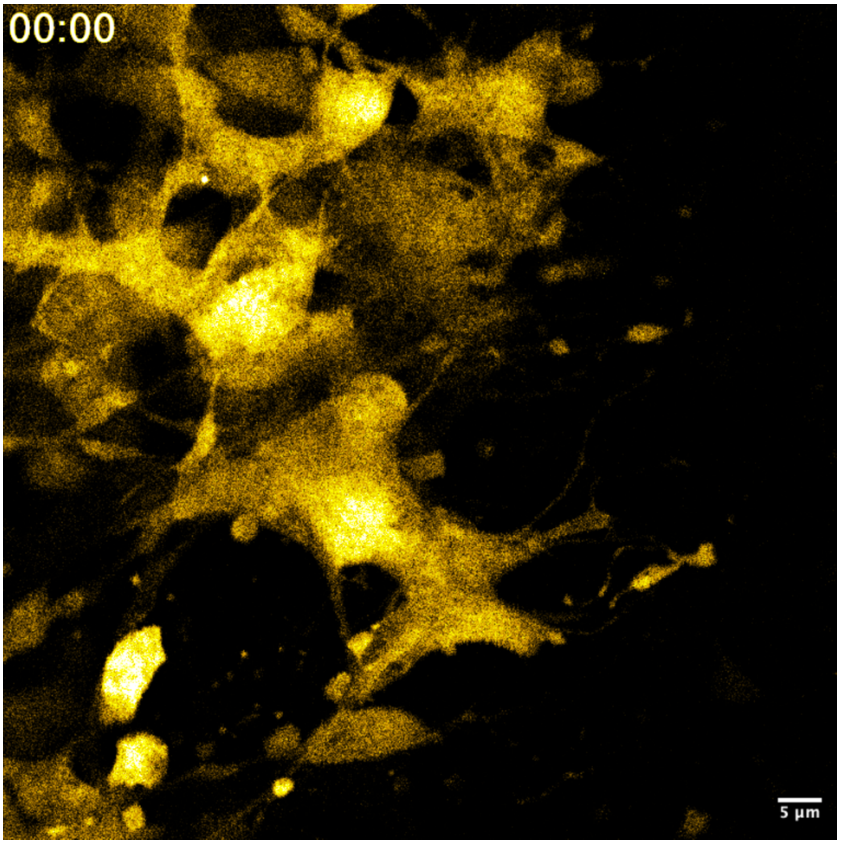



**Movie S7. Live imaging of *EpiA:RFP* transgenic animals shows gaps between cells during pharyngeal convergence.**

A 6dpa *EpiA:RFP* animal shows PECs with long extensions connecting to each other with visible gaps between cells. Scale bar: 5µm.

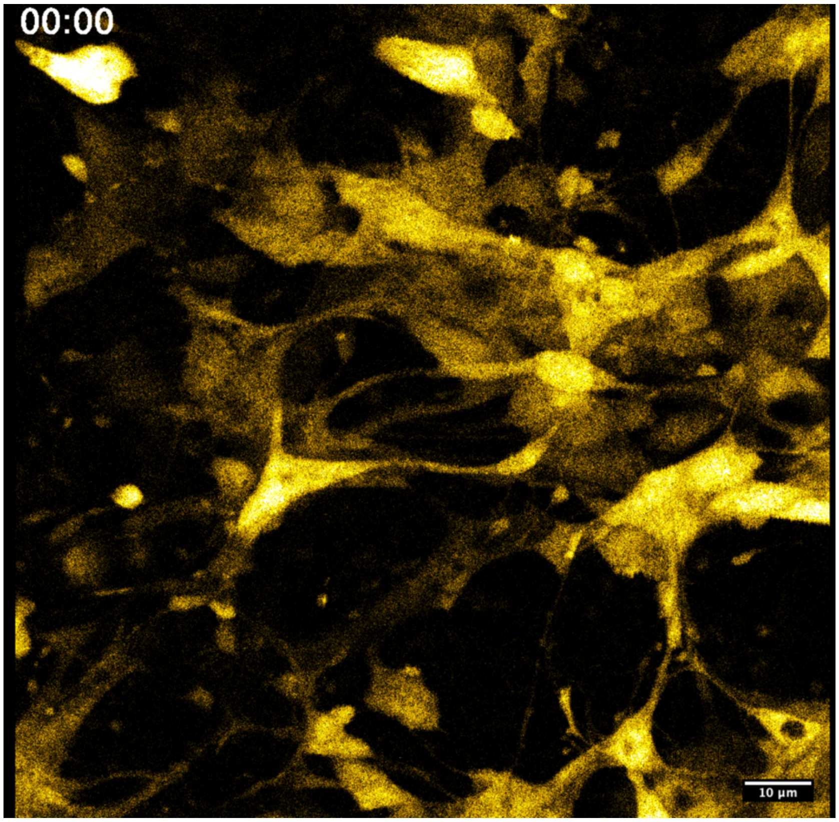


**Movie S8. Pharyngeal cells possess stable connections after contact with each other.**
A 6dpa *EpiA:RFP* animal shows PECs with long extensions that do not contract or extend over time. Scale bar: 10µm.

**Data S1. Source Data**

This file contains all quantitative data and statistical information across all figures. Individual tabs indicate the corresponding panels.

**Data S2. Live imaging tracking data**

This file contains all event measurements (contractions and elongations) quantified during regeneration live imaging experiments.

**Data S3. Raw and normalized read counts for RNAseq and differential expression analysis results.**

This file contains results of the bulk RNAseq experiment in Figure S5.
